# Pneumolysin allelic variation shapes pathogenicity in a genetic background-dependent manner

**DOI:** 10.64898/2026.12.14.774079

**Authors:** Christine Chevalier, Lucile Le Chevalier-Sontag, Clarisabel Garcia Rodriguez, Harry C.H. Hung, Stephanie W. Lo, Leonardo Gonzalez-Smith, Endre Csaba Pal, Elisa Gomez Perdiguero, Melanie A. Hamon

## Abstract

*Streptococcus pneumoniae* is an obligate human pathobiont living at the commensal–pathogen interface, colonizing the nasopharynx of healthy carriers while also remaining a leading cause of death from lower respiratory and invasive infections worldwide. Pneumolysin (PLY), is a cholesterol-dependent cytolysin and a bacterial factor conserved across pneumococcal lineages and drives important processes in the host such as tissue damage, immune evasion, and inflammatory injury. Interestingly, Spn strains harbor different PLY alleles, for which their function remains poorly defined. To uncouple allelic effects from genetic background, we engineered alleles 1, 2, and 10 in an isogenic background strain for comparison. Alleles differed in protein expression, subcellular localization, and epithelial cell membrane damage, not always correlating with hemolytic activity. In a murine model, alleles strongly influenced bacterial burden, disease severity, innate immune responses, and tissue damage independently of bacterial burden. Strikingly, even slight differences between alleles 1 and 2 dramatically affected toxin activity *in vitro* and infection outcome *in vivo*, revealing intrinsic sequence-level properties. Conversely, expressing allele 10 in different lineage backgrounds showed that genetic context strongly shapes PLY-associated phenotypes. Together, our results reveal intrinsic properties of PLY in orchestrating tissue tropism and inflammatory responses in the respiratory tract, and provide insight into how natural variation in a multifunctional toxin shapes host-pathogen interactions and disease outcome.

**IMPORTANCE:** *Streptococcus pneumoniae* remains a major global health threat, causing hundreds of thousands of deaths annually despite vaccination campaigns. Understanding the bacterial determinants which make some strains highly pathogenic while others colonize us harmlessly is essential for predicting severe outcomes. We show that natural variants of pneumolysin, a toxin produced by all pneumococcal strains, have intrinsic activities, differing in how they spread witin the host, damage cells, and activate immunity. Its cytotoxicity is generally assessed by its ability to lyse red blood cells, however, we demonstrate it does not correlate with its capacity to damage epithelial cells or predict disease severity. Crucially, each variant’s effect depends on the PLY allele carried but also on the carrying strain’s genetic background: a toxin’s contribution to disease cannot be deduced from its alleleic identity alone. These findings caution against extrapolating data from only some reference variant toxin: *pneumolysin*-based vaccines, biomarkers, and drugs should be tested across variants and strain backgrounds to ensure broad efficacy.

## INTRODUCTION

The Gram-positive bacterium *Streptococcus pneumoniae* (*Spn*) is a pathobiont mainly carried asymptomatically in the nasopharyngeal tract and in some cases causes diseases such as pneumonia, bacteremia, and meningitis upon invasion into the lungs, blood or meninges, respectively (1). Although carriage is a prerequisite for invasive disease, the processes governing either outcome are incompletely understood. They are complex and multifactorial, relying on an interplay between bacterial factors and host cell responses, which also includes immune defense mechanisms (2–6).

On the bacterial side, capsular polysaccharides are major determinants of pneumococcal pathogenicity, although their contribution to disease varies according to serotype and depends on additional bacterial and host factors. The capsule constitutes the primary antigenic target of the pneumococcal conjugate vaccines (7–9) and for a long time was used to categorize the different strains. Based on differences in the capsular polysaccharide, more than 100 serotypes have been identified. However, capsular typing alone does not fully capture the diversity of pneumococcal population, as the same serotype may occur in genetically distinct lineages and, conversely, closely related strains may express different serotypes as a result of capsular switching (10, 11). To describe this genetic diversity, whole-genome sequencing has recently been used to define Global Pneumococcal Sequence Clusters (GPSCs), to group isolates according to overall genomic similarity and provides a consistent baseline for comparing pneumococcal lineages (8). To date, more than 900 GPSCs have been identified, offering a more precise representation of the pneumococcal populations and enabling better investigation of serotype diversity, capsular switching, antimicrobial resistance, and the impact of vaccination (12). Beyond population-level diversity, individual pneumococcal proteins, such as pneumococcal surface protein C (PspC) (13), pneumococcal surface protein A (PspA) (14), and pneumolysin (PLY) (15), also exhibit sequence variation across pneumococcal lineages. Such protein-level polymorphisms raise important questions about their functional consequences and their potential impact on host-pathogen interactions.

The PLY toxin is a multifunctional protein of *Spn* belonging to the cholesterol-dependent cytolysin (CDC) family. Expressed by all pneumococcal strains, PLY contributes to multiple stages of the pneumococcal lifestyle, from asymptomatic colonization to invasive disease (3). Unlike most CDCs, PLY lacks an N-terminal secretion signal, leading to the main hypothesis that its release occurs primarily through autolysis (16, 17). However, the toxin can also be exported independently of bacterial autolysis or whole cell lysis, with evidence suggesting that its localization to the cell wall and subsequent peptidoglycan remodeling may contribute to its release into the extracellular environment (18–21). Once released, PLY binds to cholesterol-containing host cell membranes, oligomerizes into ring-shaped assemblies, and undergoes conformational rearrangements that drives the formation of large transmembrane pores (22–25).

The biological consequences of PLY-mediated pore formation are highly concentration-dependent: at high concentrations, PLY causes direct cytotoxicity and cell lysis, driving tissue injury and inflammation (26). On the other hand, sublytic concentrations induce limited membrane permeabilization, calcium influx, and altered cellular homeostasis, which can trigger MAPK and NF-κB signaling (27, 28), indirect TLR4 activation through the release of damage-associated molecular patterns (DAMPs) (29), and, in some contexts, membrane repair mechanisms that promote cell survival (30–32). Beyond these direct cellular effects, PLY modulates inflammatory responses via TLR4-dependent, MyD88-driven NF-κB activation (33), altering the production of pro-inflammatory cytokines and chemokines such as IL-1β, IL-8, TNF-α, and MCP-1 and contributing to the recruitment and activation of immune cells during pneumococcal infection (32, 34–39). PLY also activates the classical complement pathway by binding the Fc region of IgG, diverting complement activation away from the bacterial surface; this may reduce the local availability of opsonic components, particularly C3, and limit C3b/iC3b deposition on *Spn*, thereby decreasing opsonophagocytic clearance and promoting bacterial persistence (40–44). Altogether, PLY induces substantial cellular perturbations contributing to disruption of pulmonary barrier integrity through cytoskeletal remodeling and altered junctional proteins (45, 46), and depending on the cellular context and stage of infection, these responses may promote host defense and bacterial clearance or contribute to tissue damage and pneumococcal dissemination (32, 47).

Although the presence of PLY is conserved across all pneumococcal strains, multiple sequence variations exists, which remain largely unexplored. At least twenty variants have been described across all isolates spaning the entire protein (15). Structurally, PLY is composed of four domains (D1-D4): D1-D3 drive the conformational changes and oligomerization required for pore formation, whereas D4 mediates membrane recognition and binding (22, 48, 49). Within D4, the highly conserved undecapeptide region harbors three tryptophan residues that play a critical role in membrane interactions and pore-forming activity (25). Of the different modifications in the PLY sequence, some directly affect the structure of the protein. For instance, two deletions in D3 (Y150H and T172I) are key determinants in the non-hemolytic phenotype characteristic of allele 5, found in serotype 1 ST306 (50). Both substitutions restrict the conformational remodeling of the transmembrane β-hairpin formation necessary for pore formation. Consequently, it fails to form functional transmembrane pores despite the protein retaining membrane-binding and oligomerization capabilities,. Likewise, alleles 3, 6, 8 and 10 exhibit reduced hemolytic activity and carry amino acid variations predominantly located in D3, with additional variations in D1 in alleles 3 and 6, and in D4 in allele 10 (22, 51). Importantly, reduced pore formation activity such as that found in allele 5 does not necessarily alter pathogenicity, as strains harboring this allele are some of the most lethal. Additionally, many other PLY variants exist for which the sequence variation cannot be explained by structural differences and therefore, the functional consequences remain unknown.

PLY activity is influenced by other bacterial factors such as capsular polysaccharide expression and endogenous H_2_O_2_ production, which modulates both PLY release and haemolytic activity (52–54). Consequently, the intrinsic activity of different PLY alleles is poorly understood.To disentangle the intrinsic effect of PLY polymorphisms from the broader genetic background, we therefore expressed several PLY alleles in the same GPSC-defined lineage background and assessed their impact on localization within bacterial cells, hemolytic and cytotoxicity activity and in vivo dissemination and host response to infection.

## RESULTS

### PLY alleles show distinct associations with carriage and disease phenotypes across pneumococcal lineages

The sequence-based Global Pneumococcal Sequence Cluster (GPSC) framework provides a robust approach for characterizing the population structure of *Spn* and investigates the distribution of bacterial genetic traits across pneumococcal lineages. We successfully extracted *ply* gene sequences from 2,281 of 2,283 (99%) pneumococcal genomes included in the analysis while two isolates for which *ply* sequences could not be obtained (Supplementary Fig.S1B). Across the dataset, 45 distinct PLY alleles were identified based on their amino acid sequences. Of these, nine alleles were present in more than 10 isolates and are shown in Figure 1A. Previously described alleles such as 1, 2, 3, 5, 7, 8, 10, and 13 were identified, whereas 4, 6, 9, 11, 12, and 14-20 were not. Alleles 2 (n = 1,108) and 1 (n = 798) were the most prevalent, followed by alleles 41 (n = 98), 10 (n = 72), 35 (n = 39), 5 (n = 35), 29 (n = 19), 27 (n = 18) and 30 (n = 14). The remaining alleles (not shown Fig. 1A) were uncommon, with several represented by single isolates, further highlighting substantial diversity within PLY alleles. Thirty-seven additional alleles were identified in this study; they were compared with the previously determined allelic types (15, 51), and the new alleles were numbered 21 to 57, with allele 1 serving as the reference sequence (Supplementary Fig.S1C). Meta-analysis revealed distinct associations between PLY alleles and clinical status (Fig. 1B). Allele 1 was significantly more associated with carriage (pooled OR, 0.47; 95% CI, 0.23–0.96), whereas allele 2 was more associated with disease (pooled OR, 1.26; 95% CI, 1.05–1.50). Allele 10 was only associated with disease. These findings suggested that specific PLY alleles may be linked to distinct phenotypes. Analysis of PLY allele distribution across GPSCs further revealed differences in lineage association (Fig. 1C). Alleles 1 and 2 were distributed across multiple GPSCs, whereas several less frequent alleles were restricted to individual GPSCs. Notably, allele 10 was predominantly associated with a single GPSC 15 (corresponding to serotype 7F) and showed a more restricted lineage distribution. Despite the broad distribution of alleles 1 and 2, individual GPSCs were generally characterized by a predominant PLY allele rather than by a random distribution of multiple alleles. These data suggest that the combination of the genetic background with the PLY allele are important for determining its function.

**Figure 1:**
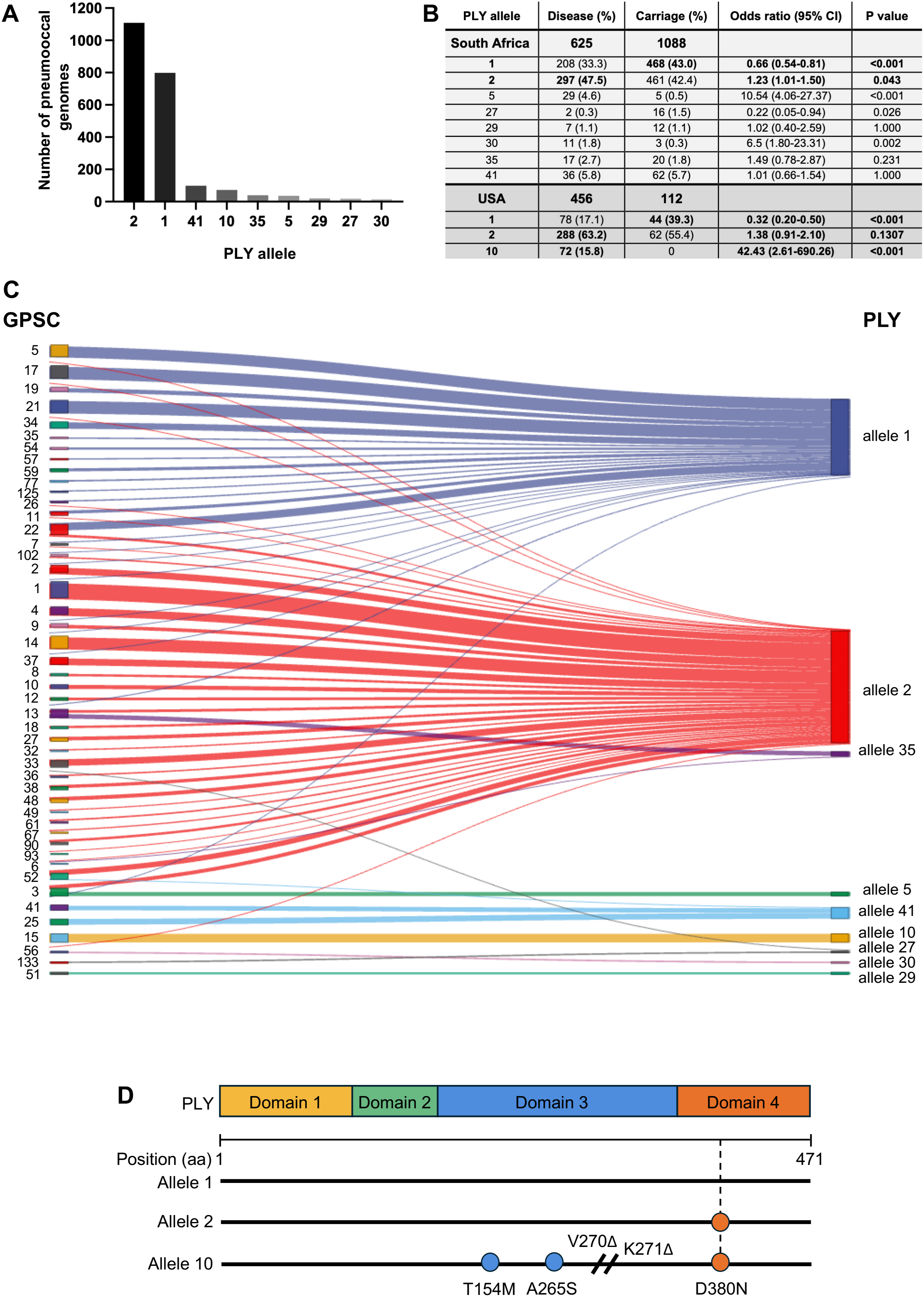
Invasiness of different PLY alleles. **(A)** The number (n>10) of genomes (y axis) of each PLY alleles in a collection of 2281 pneumococcal genomes from children under seven years of age from South Africa and United States. (**B)** Frequency and odds ratio for invasiveness by PLY alleles and by country. **(C)** Sankey plot of GPSC (Global Pneumococcal Sequence Cluster) and PLY alleles in a collection of 2181 pneumococcal genomes from children under seven years of age from South Africa and United States. Each right bar represents allele PLY shown as being distributed into multiple GPSCs clusters, represented by the bar on the left. The different colours and the number show the different clusters produced by GPSC. **(D)** PLY protein comprises 471 amino acids and 4 domains. Allele 1 is the reference sequence. Alleles 2 and 10 share the D380N mutation in domain 4. Allele 10 carries 2 additional mutations (T154M and A265S) and 2 deletions (V270Δ and K271Δ), all located in domain 3.

### PLY alleles 1, 2, and 10 are expressed in a common genetic background

Based on the GPSC analysis performed, we identified PLY alleles 1, 2, and 10 as candidates with profiles of interest for functional studies: allele 1 is the reference sequence, allele 2 carries a single substitution (D280N), and allele 10 carried three substitutions (T154M, A265S, and D380N) and two deletions (V270Δ, K271Δ) (51) (Fig. 1D). We therefore sought to determine whether these alleles displayed distinct functional properties when expressed in a common genetic background. To address this question, recombinant strains were generated by inserting PLY Alleles 1, 2 and 10 into the *ply* locus of the GPSC 27-definited lineage background, serotype 4 which also includes a point mutation in *rpsL*, a tool used to generate marker less mutants (55, 56) (Supplementary Fig. S2A). Two series of mutants were made either in the presence or absence of the capsule (cps) (Supplementary Fig. S2B). All mutants carry the same promoter, located ∼1,500 bp upstream of *ply*, which drives the entire conserved five-gene operon in which *ply* is the distal gene (57). Sequencing of the 492-bp region upstream of *ply* and of the protein coding region in the three strains confirmed the substitutions and deletions located in the PLY protein-coding region, previously described for allele 2 and 10 (51), and did not reveal any additional mutations introduced by cloning and recombination (Supplementary Fig. S3A-B).

### PLY alleles differ in protein localization and levels

To understand whether the different PLY alleles affected protein localization, we monitored PLY levels in different bacterial compartments during mid-exponential and stationary phases by immunoblotting cell fractions. During mid-exponential phase, most PLY was recovered from the cell wall faction, while very little was found in the supernatant. When comparing the different alleles, no significant differences were observed between alleles 1 and 2 in the supernatant, cell wall, or protoplast fractions, irrespective of capsule presence (Fig. 2A and supplementary Fig. S4). In contrast, allele 10 was generally more abundant in both the cell wall and the supernatant. During the stationary phase, a significantly greater amount of PLY was recovered in the supernatant fraction for all alleles compared to mid-exponential phase. Similarly to mid-exponential phase, allele 10 was recovered more than the other alleles and the absence of the capsule further increased levels in the cell wall and protoplast fraction.

**Figure 2:**
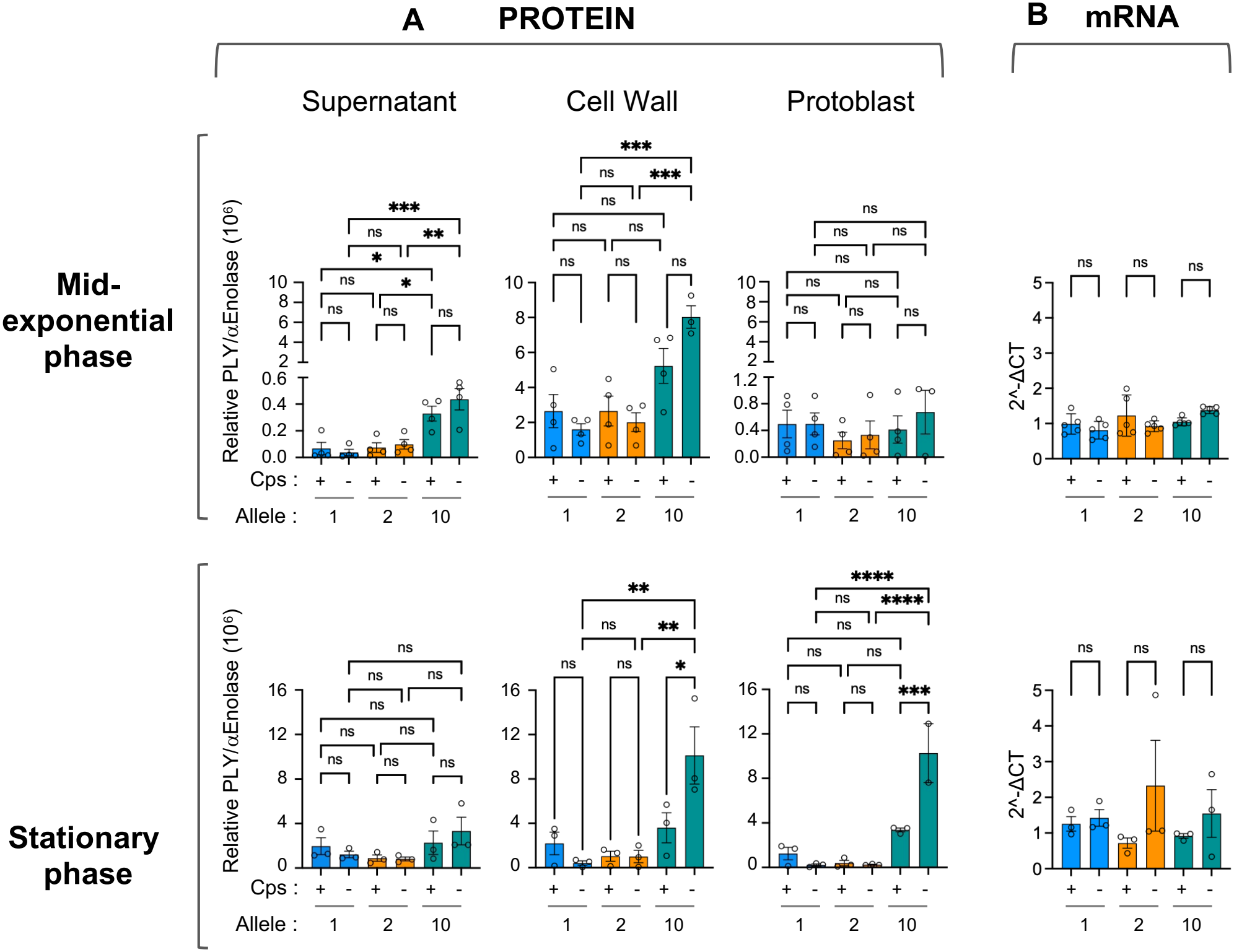
Levels of PLY protein and *ply* mRNA according to alleles during bacterial growth. **(A)** Immunoblot detection of different PLY alleles following strains mutant growth in BHI at mid-exponential phase ∼0.6 OD_600_ and stationary phase: PLY allele −1 (blue), −2 (orange) and −10 (green) mutant strains ± capsule (Cps). Bars represent mean ± SEM of 3 or 4 biological replicates. Values expressed as normalized band intensity relative to α-Enolase. Statistical significance was determined by Ordinary one-way ANOVA multiple comparisons (ns: no significant, *p < 0.05, **p < 0.01, ***p < 0.001, ****p < 0.0001). Representative image of immunoblot in fig. S1B. **(B)** Relative expression of *ply* mRNA as detected by qPCR analysis of different PLY alleles following strains mutant growth in BHI at mid-exponential phase ∼0.6 OD_600_ and stationary phase: PLY allele −1 (blue), −2 (orange) and −10 (green) mutant strains ± capsule (Cps). Gene expression was normalized to the housekeeping *gyrA* gene and calculated by the comparative cycle threshold (2^-ΔCT using housekeeping gene as control) method. Bars represent mean ± SEM of n=3 or 5 biological replicates. Ordinary one-way ANOVA multiple comparisons was used for the statistical analyses (ns: no significant).

To determine whether these differences in protein abundance were associated with differences in transcription, we quantified *ply* transcript levels by quantitative PCR. No significant differences in *ply* mRNA levels were observed among the three alleles at either mid-exponential or stationary phases (Fig. 2B), indicating that the differences observed at the PLY protein level were not associated with changes in *ply* gene transcription.

These enexpected results demonstrate that the sequence of PLY alleles affects protein level and localization, despite comparable levels of PLY transcription and identical promoter regions (Supplementary Fig. S3), suggesting a post transcriptional effect of PLY allele 10.

### PLY alleles differentially impact host cell membrane integrity independently of hemolytic activity

In order to compare the activity of the different alleles, we assessed hemolytic activity in the different bacterial compartments in mid-exponential and stationary phases in bacterial growth medium (Supplementary Fig. S5). Hemolytic activity was detected in the cell wall fraction throughout bacterial growth, consistent with the localization of PLY protein in this compartment. Allele 10 exhibited very low to undetectectable hemolytic activity, whereas alleles 1 and 2 displayed comparable levels of activity throughout bacterial growth.

To evaluate whether hemolytic activity correlated with cytotoxicity toward epithelial cells, we performed *in vitro* infections of RPMI 2650 nasal septum-derived epithelial cells, a nasal epithelium model and A549 lung cells, a type II pneumocyte-like model with the different recombinant strains at a multiplicity of infection of 10 (MOI 10), and measure LDH release. At 1 h post-challenge, in both nasal and lung epithelial cells, strains carrying PLY alleles 2 and 10 induced significantly higher LDH release compared to the strain carrying allele 1 or uninfected controls, indicating increased membrane damage (Fig. 3A). This phenotype was independent of capsule presence, as uncapsulated strains showed a similar trend. The observed differences could not be attributed to variations in infection efficency, as recovered CFUs were comparable between all strains (Fig. 3B). Surprisingly, hemolytic potential, which is the same between alleles 1 and 2, could not explain the difference in LDH release, which was significantly higher with allele 2 (Fig. 3A and Supplementary Fig. S5). Similarly, although allele 10 has a very low hemolytic potential in the mid-exponential phase, its presence correlates with high cell membrane damage that is greater in nasal septum epithelial cells than in type II lung epithelial cells. Following 24 h of antibiotic treatment, LDH release associated with alleles 2 and 10 decreased, suggesting that the induced membrane damage was at least partially reversible and did not lead to cell death (Supplementary Fig. S6A-B).

**Figure 3:**
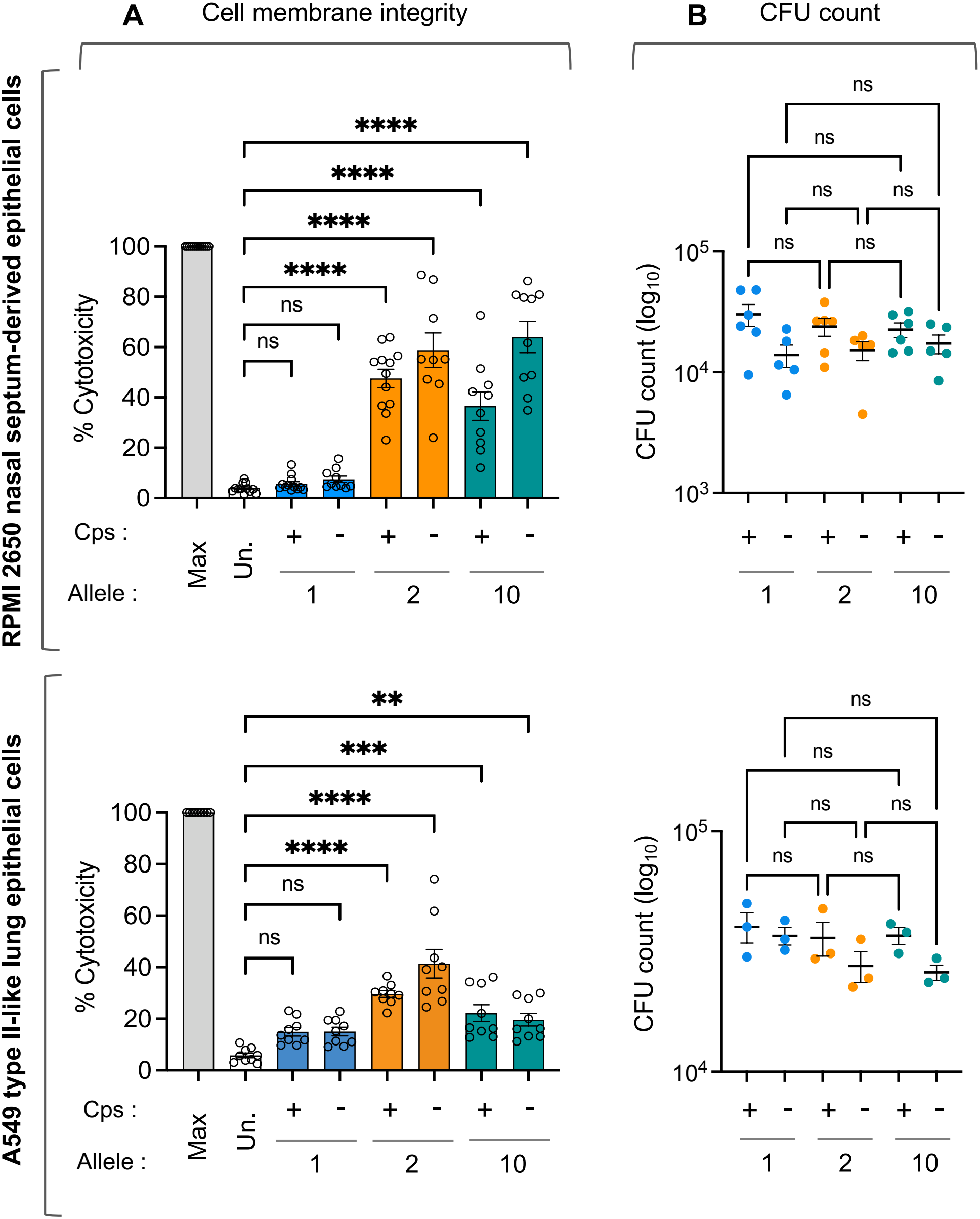
Epithelial cytotoxicity of different PLY alleles. **(A)** Cell membrane integrity was measured by lactate dehydrogenase (LDH) release assay in RPMI 2650 nasal septum-derived epithelial cells (ATCC CCL-30), a nasal epithelium model and A549 lung cells (ATCC CCL-185), a type II pneumocyte-like model, after 1 hour challenge with PLY allele −1 (blue), −2 (orange) and −10 (green) mutant strains ± capsule (Cps) at MOI 10, uninfected cells (white) and Max (grey) represents total lysis of uninfected cells. LDH release is expressed as a percentage cytotoxicity of total cell lysis induced by chemical detergent. Bars represent mean ± SEM of n = 3 (9 tech rep) or 4 (∼10 tech rep) biological replicates. **(B)** Number of colony-forming units (CFUs) recovered at 1-hour post challenge in nasal and Lung epithelial cells for Ply allele −1 (blue), −2 (orange) and −10 (green) mutant strains ± capsule (Cps) at MOI 10. Statistical significance was determined by Ordinary one-way ANOVA multiple comparisons (ns: no significant, *p < 0.05, **p < 0.005, ***p < 0.0005, ****p < 0.0001).

These finding indicate that the extent of epithelial cell damage does not correlate with the allele’s hemolytic activity alone, indicating that protein activity is different depending on the host cell type. Although it is common to associate hemolytic activity with cell cytotoxicity, our results clearly show that one does not predict the other.

### PLY alleles strongly impact *in vivo* bacterial burden and disease severity

To compare the role of the different PLY alleles *in vivo*, mice were intranasally inoculated with ∼4 × 10⁸ CFUs of the encapsulated recombinant strains. Infection was monitored for 2 days and clinical symptoms were assessed at 1 and 2 days post-challenge using a sickness score ranging from 0 to 3 according to disease severity (Fig. 4A). At 2 days post-challenge, nasal lavages (NAL), bronchoalveolar lavage fluids (BALFs), lungs, and spleens were collected to determine bacterial burdens by CFUs enumeration (Fig. 4B).

**Figure 4:**
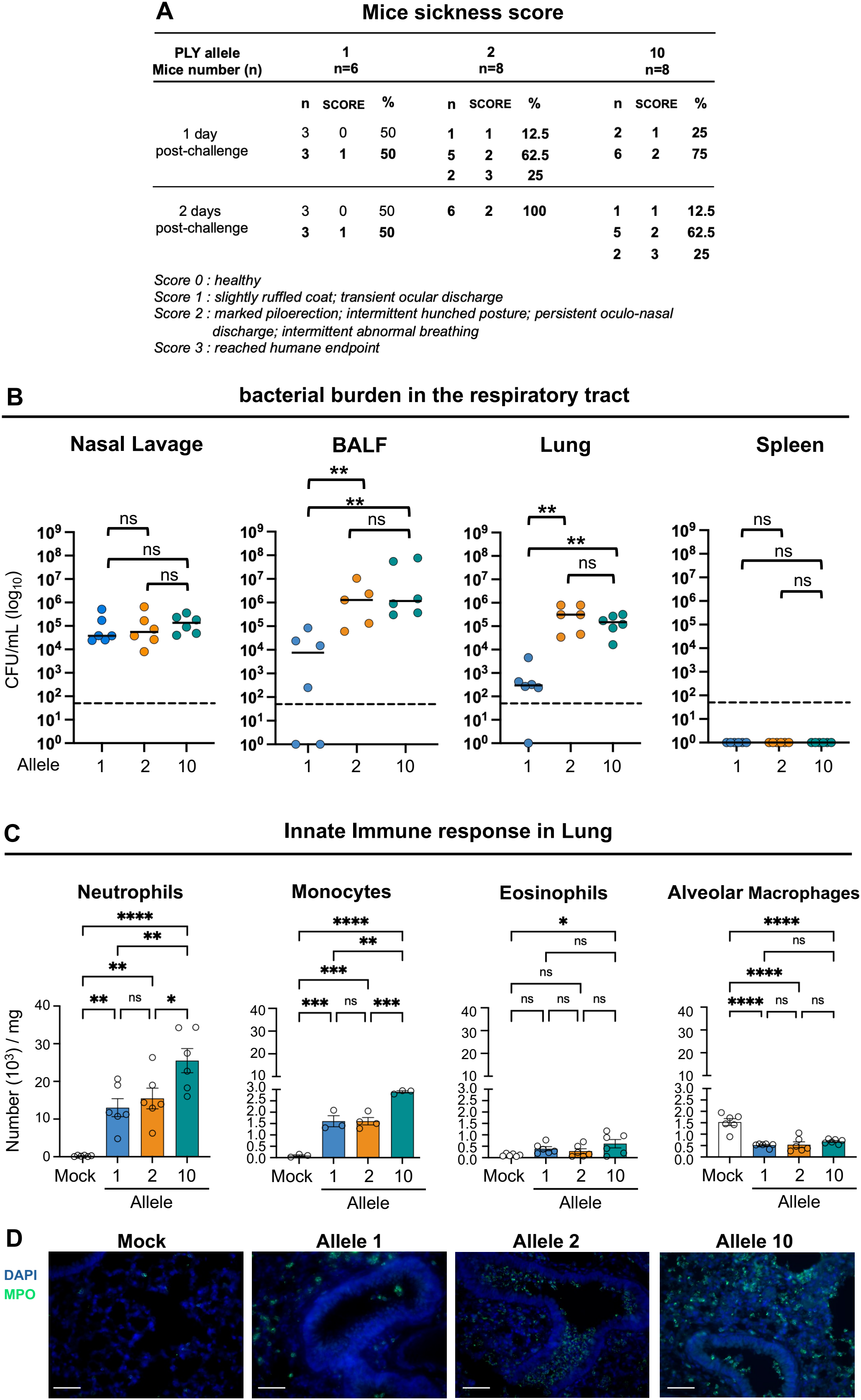
Clinical signs of mice, bacterial burden and pulmonary innate immune response with different PLY allele. Mice were challenged intranasally with ∼4.10^8^ CFU of PLY allele 1 (CI195 strain), PLY allele 2 (CI196 strain), PLY allele 10 (CI197 strain) and PBS (mock), then collection of nasal lavages, BALFs, lungs and spleens at 2 days post-challenge. **(A)** Clinical signs of mice at 1- and 2-days post-challenge of PLY allele 1, 2 or 10 strains with a mouse sickness score (from 0 to 3). **(B)** Bacterial burden at 2 days post-challenge in the respiratory tract represented by CFU counts on 5 µg ml^−1^ gentamicin Columbia blood agar selection plates from the nasal lavage, BALFs, lung and spleen of infected mice with PLY allele 1 (CI195 strain, blue), PLY allele 2 (CI196 strain, orange) and PLY allele 10 (CI197 strain, green), n=3 biological replicates, median values indicated by a bar. Dotted line indicates the limit of detection (50 CFU/mL). Mann-Whitney U test was used for the statistical analyses ns: no significant, *p = 0.01, **p < 0.01. **(C)** Innate immune response in lung of mice at 2 days post-challenge, Neutrophils (CD45+ SiglecF- Ly6G+ CD11b+), Monocytes (CD45+ Ly6G- SiglecF- CD11b+ CD3e- Ly6c+), Eosinophils (CD45+ Ly6G- SiglecF+ CD11b+) Alveolar Macrophages (CD45+ Ly6G- SiglecF+ CD11b-), n=2 biological replicates, mean ± SEM. Statistical significance was determined by ordinary one-way ANOVA (ns: no significant, *p < 0.05, **p < 0.01, ***p < 0.001, ****p < 0.0001). **(D)** Representative immunofluorescense staining with anti-myeloperoxidase (MPO) antibody (Green) and DAPI (blue) on lung tissue sections. scale bar 20 mm.

At 1 and 2 days post-chalenge, mice infected with the strain carrying allele 1 displayed only mild clinical signs, with 50% of mice exhibiting a sickness score of 1 (slightly ruffled coat and transient ocular discharge), and the remainted remaining clinically healthy (score 0) (Fig. 4A). In contrast, the strains carrying alleles 2 or 10 caused significantly stronger disease phenotypes, including marked piloerection, intermittent hunched posture, persistent oculo-nasal discharge and intermittent abnormal breathing (score 2), and even some progressing to death or requiring humane euthanasia (score 3) (Fig. 4A). The recovered bacterial counts from the various organs were consistent with the observed sickness score. No differences between strains were observed in the nasal lavage (NAL) indicating that all mice were similarly infected. However, in the broncho-alveolar lavage (BALF) and the lung tissues, we observed a 100- (2-log) and 1,000-fold (3-log) difference respectively, with strains expressing allele 1 having fewer bacteria than those carrying alleles 2 or 10 (Fig. 4B). Of note, no bacteria were recovered from the spleens of mice infected with any of the recombinant strains, indicating that the increased bacterial burden associated with alleles 2 and 10 was not accompanied by detectable systemic dissemination at this time point (Fig. 4B).

Overall, the data demonstrate that strains carrying PLY allele 2 and 10 induced more severe clinical outcomes and substantially higher bacterial burdens in the lower respiratory tract compared with the strain carrying allele 1, despite equivalent colonization of the upper respiratory tract. These results therefore suggest a differential capacity of PLY alleles to dessiminate and promote lung infection and disease. Interestingly, these results correlate with the results displayed in Figure 3 and indicate that measuring cytotoxicity *ex vivo* is a better indicator of invasive pneumococcal infection than hemolytic activity. In addition, these findings suggest that the PLY allele plays a decisive and intrinsic role in tissue tropism during pneumococal infection.

### PLY alleles influence the pulmonary innate immune response independently of bacterial burden

To investigate whether differences in bacterial burden and disease severity were associated with distinct inflammatory phenotypes, immune cell recruitment were monitored throughout the respiratory tract (Fig. 4B-D and supplementary Fig. S7-8).

As we observed that infection with the strain carrying allele 1 induced only mild clinical signs and very few bacteria were recovered from the lung, we anticipated that the immune infiltrate would mirror these results. Surprisingly, we observed significant recruitment of neutrophils and monocytes to the respiratory tract (NAL, BALFs and lungs). Neutrophils were also visualized by staining with Myeloperoxydase (MPO) in histological sections of lung tissue infected with the strain carrying allele 1. Therefore, this strain has the ability to elicit an inflammatory response similar to the strain carrying allele 2 eventhough many more bacteria were recovered from the infected lung. The strain carrying allele 10 displayed an even greater infiltrate than allele 2, also clearly visualized in histology sections eventhough both strains were recovered in similar numbers from the lung. No detectable innate immune response was observed in the spleen (Supplementary Fig. S8C), consistent with the absence of detectable bacterial dissemination for the three recombinant strains.

Taken together, these results indicate that the inflammatory infiltrate does not correlate with the number of bacteria recovered or with the disease symptoms. Importantly, the comparable immune cell recruitment observed across recombinant strains is consistent with a role for the PLY allele in shaping tissue tropism, rather than the host innate immune response.

### PLY alleles differentially alter tissue integrity

To evaluate the effect of the different strains on tissue integrity, we examinated histological sections of the nasal cavity and lung by hematoxylin and eosin (H&E) staining and bacterial distribution by immunofluorescence (IF) using a specific antibody (Fig. 5).

**Figure 5:**
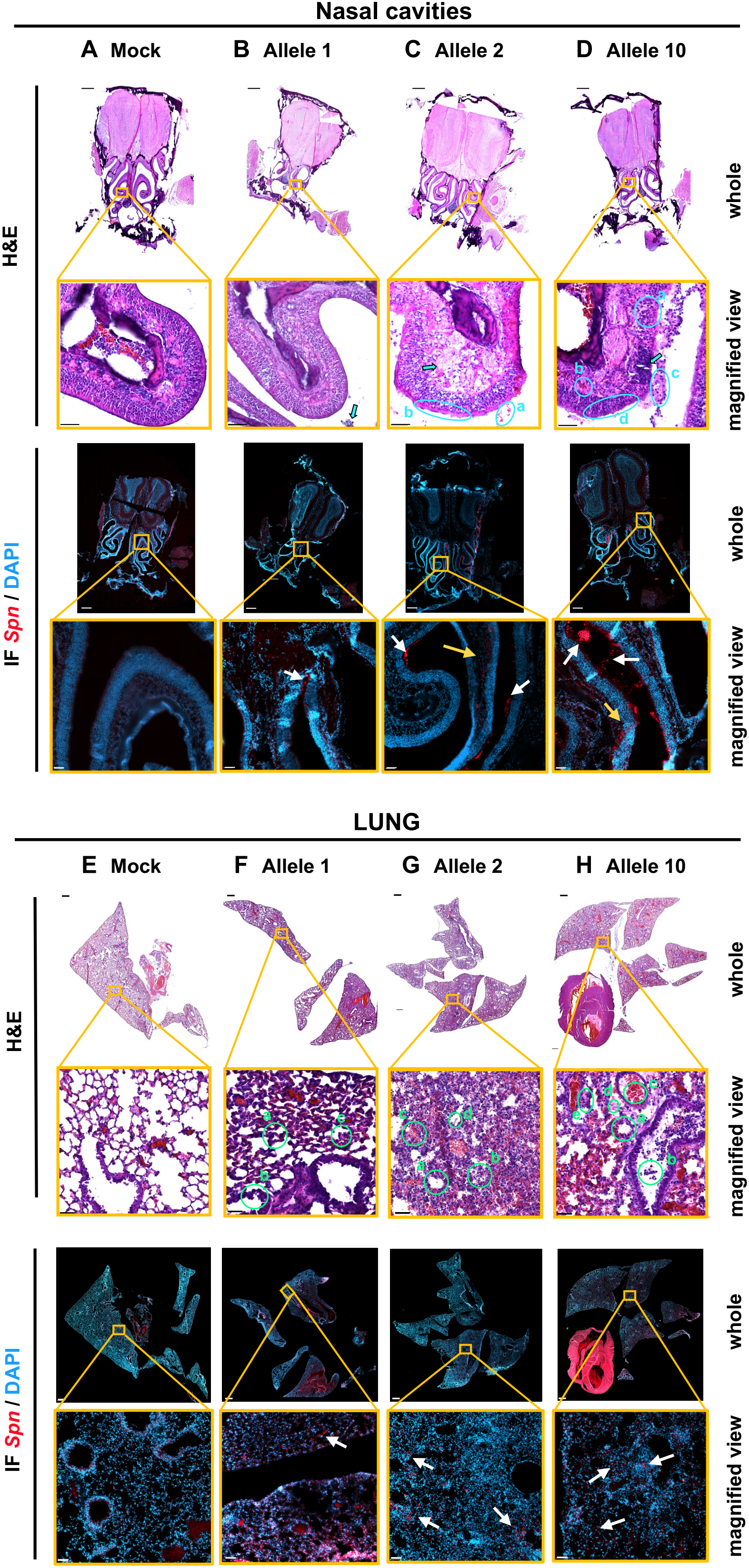
Bacterial distribution and histology of the infected nasal cavities and lungs. Microscopic images of nasal cavities and lung histology sections from mice challenged intranasally with ∼4.10^8^ CFU of PLY allele 1 strain (**B, F**), PLY allele 2 strain (**C, G**) and PLY allele 10 strain (**D, H**) and mock-infected control (**A, E**), colonized for 2 days. Hematoxylin and eosin staining (H&E) nuclei in blue/violet; erythrocytes in cherry red, scale bar 500 mm. Magnified view with focal area for mock-infected control, PLY allele-1, −2 and −10; scale bar 50 mm. *Spn* bacteria (red) detected by immunofluorescence (IF) using *Spn* antibody and tissue were labeled by DAPI; scale bar 500 mm. Magnified view with a focal area of *Spn*; scale bar 50 mm. Representative H&E and IF images from adjacent sections of the same tissue. For the H&E stain, the magnified view was taken from a region representative of the bacterial distribution observed across the section.

The nasal cavity from a mock-infected mouse displayed normal histological architecture, characterized by an intact pseudostratified ciliated respiratory epithelium lining the turbinates and septum, a regular ciliated border, physiological goblet cell density, and absence of inflammatory cell infiltration or epithelial damage (Fig. 5A). The mucus layer is poorly preserved in sample preparation and cannot be evaluated in our images. Infection with the strain carrying allele 1 resulted in largely preserved tissue architecture, very similar to mock-infected mice, showing few scattered neutrophils within the lumen (blue arrow) (Fig. 5B). By IF, the bacterial signal localized in close proximity to the epithelium, where mucus would be located (white arrow) (Fig. 5B). In contrast, infection with strains carrying allele 2 or 10 produced severe tissue alterations (Fig. 5C-D). With PLY allele 2, the epithelium is disorganized (blue arrow), the lumen contains blood and occasional neutrophils (blue circle: a). Mucosal thickening was noted, along with sqamous epithelial changes, indicating tissue remodeling (blue circle: b) (Fig. 5C). By IF, multifocal bacterial aggregates were present at the air epithelium interface and where mucus would be located (white barrow), and tissue invasion is observed (orange arrow). (Fig. 5C). The strain carrying allele 10 produced tissue alterations similary to the allele 2 strain but with more severe tissue damage, thinning of the mucosal membrane (blue circle: a), blood in the mucosa (blue cercle: b), neutrophils in mucus exudate (green circle: c), necrotic features including pyknotic nuclei (blue circle: d) and basement membrane rupture (blue arrow) (Fig. 5D). By IF large multifocal bacterial aggregates were present at the air epithelium interface and where mucus would be located (white barrow), and tissue invasion is observed (orange arrow). (Fig. 5D). Surprisingly, the bacterial burden in nasal lavage observed in Figure 5B recoverend similar numbers of bacteria among the three PLY alleles, indicating that luminal bacterial burden is comparable among strains. However, images in Figure 5C and D clearly show a higher bacterial burden for alleles 2 and 10 in the tissues, indicating higher invasiveness of these strains compared to the allele 1 strain.

A similar analysis as above in the nasal cavity was performed in lung tissue sections. The lung from mock-infected mouse displayed a normal histological architecture characterized by the thin and regular walls of the alveoli and a normal bronchial pseudostratified epithelium (Fig. 5E). Infection with the strain carrying PLY allele 1 resulted in relatively localized histopathological alterations including alveolar septal thickening (green circle: a), disorganization of bronchial epithelial cells (green circle: b), and fibrin deposition (green circle: c) (Fig. 5F). By IF, bacterial clusters were confined to limited lung areas (white arrow) (Fig. 5F). In contrast, infection with the strain carrying allele 2 induced substantially greater pulmonary injury compared the allele 1 strain. Tissue injury is characterized by a loss of alveolar architecture, reduced alveolar spaces, and severe epithelial damage (green circle: a). Neutrophilic inflammatory infiltrates (green circle: b), alveolar hemorrhages (green circle: c), and fibrin deposits are also observed (green circle: d) (Fig. 5G). By IF, this pattern was associated with a more diffuse bacterial distribution throughout the lung tissue shown compared to the allele 1 strain (white arrow) (Fig. 5G). The most pronounced histopathological alterations were observed following infection with the strain carrying allele 10 which resulted in extensive loss of alveolar architecture, markedly reduced airspaces and severe epithelial damage (green circle: a). Prominent neutrophilic infiltration (green circle: b), intra-alveolar hemorrhage (green circle: c), more fibrin deposits (green circle: d) and severe tissue injury with apoptotic features were also observed (green circle: e) (Fig. 5H). By IF, bacterial distribution was diffuse and homogeneous within lung tissues (white arrow) (Fig. 5H).

Collectively, we observe a progressive increase in histopathological severity among alleles 1, 2, and 10 in the nasal cavities and lungs, further supporting a differential tissue pathogenicity associated with PLY allelic variation. These observations suggest an intrinsic role of PLY in tissue tropism, as allelic variation alone is sufficient to modulate bacterial distribution patterns and the extent of tissue injury within the nasal and lung tissues.

### Lineage background strongly influences phenotypes associated with PLY alleles

So far, our results show that PLY alleles are sufficient to modify *in vitro* and *in vivo* phenotypes of the same bacterial background lineage. To understand the impact of the background on the PLY dependent phenotypes, we studied the different alleles in their respective natural contexts, within GPSC-defined lineage backgrounds.

Thus, we compared LDH release from RPMI 2650 nasal septum-derived epithelial cells, a nasal epithelium model and A549 lung cells, a type II pneumocyte-like model exposed to GPSC 23 carrying allele 1, GPSC 27 carrying allele 2, or the GPSC 15 carrying allele 10 (Fig. 6A, B). Infection efficiency, assessed at a multiplicity of infection (MOI) of 10, was comparable between the three strains, with ∼10⁴-10⁵ bacteria recovered from infected cells (Fig. 6A-B).

**Figure 6:**
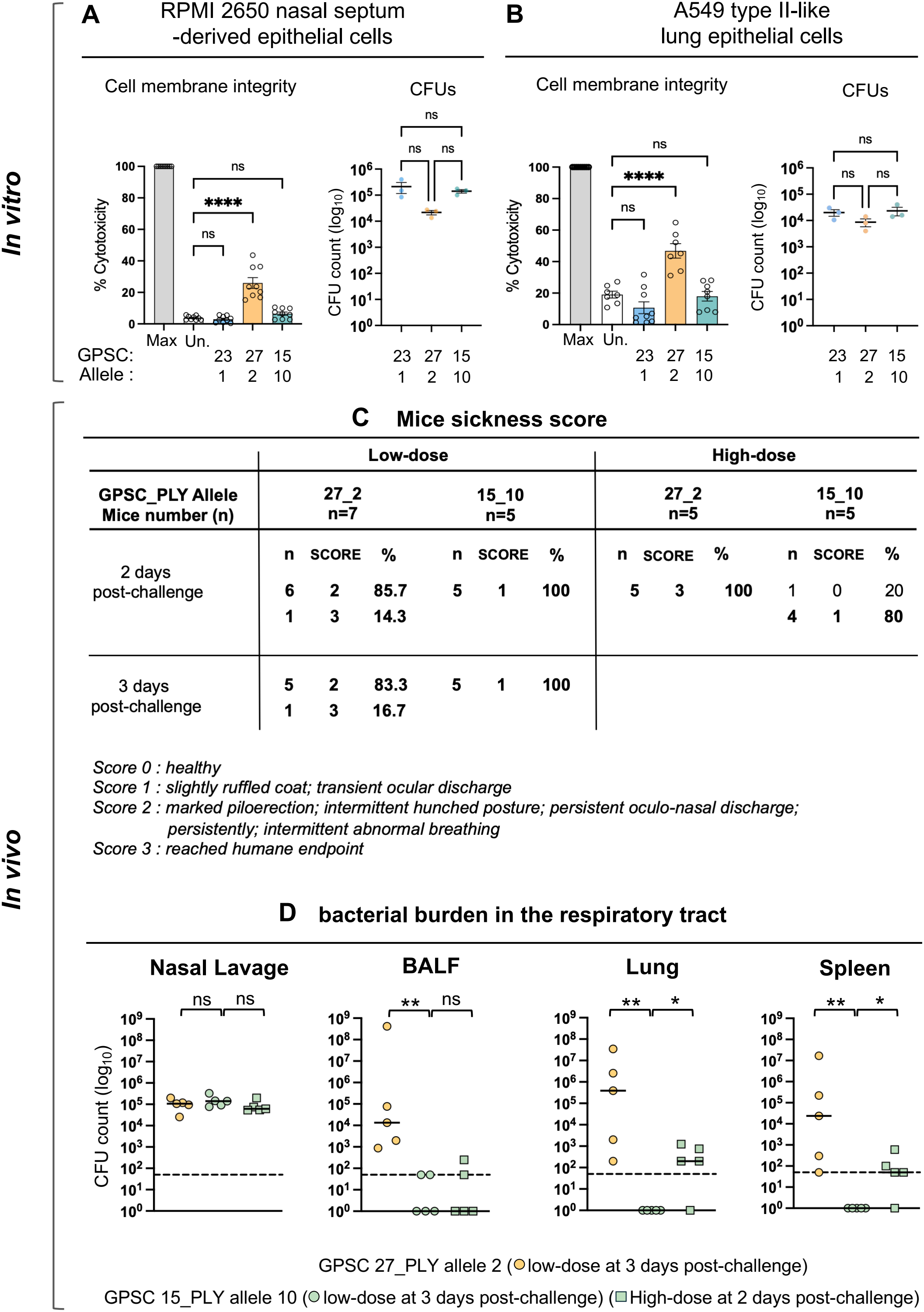
*In vitro* and *in vivo* challenge with the PLY alleles in their wild type strains **(A)** In RPMI 2650 nasal septum-derived epithelial cells (ATCC CCL-30), a nasal epithelium model and **(B)** in A549 lung cells (ATCC CCL-185), a type II pneumocyte-like model, CFU count at 1 h post-challenge for wild type GSPC 23 (PLY allele 1), GSPC 27 (PLY allele 2), GSPC 15 (PLY allele 10) and uninfected control (Un). Bars represent mean ± SEM of n = 3 biological replicates. Statistical significance was determined by Ordinary one-way ANOVA multiple comparisons (ns: no significant). Cell membrane integrity was measured by lactate dehydrogenase (LDH) release assay at 1 h post-challenge and was expressed as a percentage cytotoxicity of total cell lysis (Max) induced by chemical detergent. Bars represent mean ± SEM of n = 3 (7-9 tech rep) biological replicates. Statistical significance was determined by Ordinary one-way ANOVA multiple comparisons (ns: no significant, ****p<0.0001). **(C)** Clinical signs of mice at 2- and 3-days post-challenge intranasally with low-dose (∼5.10^6^ CFU) and high-dose (∼5.10^7^ CFU) of GSPC 27 control (PLY allele 2) and GSPC 15 (PLY allele 10) infected with low- and high-dose expressed with a mouse sickness score (from 0 to 3). **(D)** Bacterial burden in the respiratory tract represented by CFU counts on 5 µg ml^−1^ gentamicin Columbia blood agar selection at 3 days post-challenge in mice with low-dose GSPC 27 and 15 (circle symbol). And in mice, CFU counts at 2 days post-challenge with high-dose strain GSPC 15 (square symbol). n = 2 biological replicates, lines are the median and statistical significance was calculated by Mann-Whitney, test two-tailed unpaired no parametric, ns: not significant, *p<0.05, **p<0.008.

In parallel, the *in vivo* consequences of these parental strains bearing the different PLY alleles were also evaluated. PLY allele 1, which in the GPSC 27 recombinant background showed an absence of cytotoxicity towards nasal and lung epithelial cells (Fig. 3A), retained the same attenuated phenotype in its natural GPSC 23 lineage with low LDH release, comparable to that of uninfected cells (Fig. 6A, B). Correlated to these results, our previous *in vivo* findings showed that intranasal inoculation with GPSC 23 lineage (serotype 6B ST90) failed to induce symptomatic pneumococcal disease in mice, regardless of the inoculum dose (58). Therefore PLY allele 1, which is fully hemolytic, confers a non-cytotoxic and non-invasive phenotype regardless of the background lineage in which it is expressed. PLY allele 10 exhibited marked cytotoxicity and severe disease when placed in the GPSC 27 recombinant genetic background. In its natural background, specifically the GPSC 15 lineage, the allele 10 no longer confered this phenotype. *In vitro*, GPSC 15 induced significantly less LDH release than the control allele 2 strain replaced in its natural GPSC 27 lineage, indicating reduced epithelial membrane damage (Fig. 6A, B). *In vivo*, mice infected with the GPSC 15 lineage carrying allele 10 developed mild disease (score 1), at either the low (100%) or the high dose (80%) (Fig. 6C). Consistent with this attenuated phenotype, bacterial burdens in NAL were comparable to those of the GPSC 27 lineage control, whereas BALF, lung, and spleen bacterial loads were ∼10,000- to 100,000-fold (4- to 5-log) lower. At the high dose, the increase of the inoculum from ∼5 × 10⁶ to 5 × 10⁷ CFUs did not substantially alter bacterial burdens in NAL or BALFs but was associated with an ∼100-fold (2-log) increase in lung and spleen bacterial burdens (Fig. 6D).

Collectively, these findings demonstrate that the phenotype associated with the PLY alleles are strongly dependent on the genetic background. PLY allele 1 retained an attenuated phenotype in GPSC 27 and GPSC 23 lineages, whereas allele 10, which conferred increased cytotoxicity and severe disease in the GPSC 27 lineage background, was associated with reduced epithelial damage, mild disease, and low bacterial burdens in the lower respiratory tract when expressed in its natural GPSC 15 background. Therefore, the combination between allele 10 and the genetic background is very specific and can substantially modulate the phenotypic effects associated with PLY allele variation.

## DISCUSSION

Together, our data establish that even slight allelic changes in PLY dramatically affect toxin activity *in vitro* as well as infection progression *in vivo*. Indeed, our reference strain, TIGR4 (GPSC 27) was altered in inducing cytotoxicity to cells, in its ability to be virulent as well as its *in vivo* tropism when its PLY allele 2 was replaced with either allele 1 or 10. Our results thus bring to light the function of PLY beyond the limited role attributed to it as a virulence factor. We show that PLY acts as a modulable factor at the host-pathogen interface which strongly depends on both the allele sequence and the genetic background in which the allele is expressed. It orchestrates tissue tropism, the inflammatory response, and immune evasion within the respiratory tract.

Our results suprisingly show that allelic variation in the gene encoding PLY modulates protein abundance and localization independently of transcription, eventhough it is expressed under the control of the same promoter. Indeed, allele 10 displays higher PLY protein levels than the other alleles. This could arrise from the T154M and A265S substitutions and/or V270 Δ, K271 Δ deletions in domain 3 of allele 10, which could increase folding kinetics and thermodynamic stability. A similar mechanism has been shown for other bacteria such as *Escherichia coli and Shewanella oneidensis* (59, 60). Alternatively, the increase protein level of allele 10 could be explained by synonymous mutations which can alter translation kinetics and efficiency, leading to changes in protein abundance, and disrupt co-translational folding. Indeed, Beyond the mutations and deletions in allele 10, there are also three synonymous substitutions in domain 3 (T615C) and in domain 4 (T1164C and T1257C). Each of these substitutions replaces a frequently used pneumococcal codon (GAT, GGT, and CGT) with a synonymous codon whose usage frequency is at least twofold lower (GAC, GGC, and CGC) (61). Such changes could ultimately result in conformational and stability alterations that may affect protein function (62–64). However, our study does not identify the specific mechanism underlying these differences, whether it relates to elongation kinetics or protein stability. A longer half-life of certain alleles could lead to sustained toxin abundance throughout infection, potentially enhancing cytolytic and thereby influencing disease severity (47, 65).

A key finding of this study is that the hemolytic activity of PLY and its epithelial cytotoxicity are two dissociable *in vitro* phenotypes. Allele 1 is strongly hemolytic but not cytotoxic suggesting that a functional pore-forming mechanism is not sufficient for epithelial cytotoxicity. Conversely, allele 2, differing from allele 1 only by one substitution in domain 4 (D380N), retains full hemolytic activity and cytotoxicity. As the hemolytic activity is shared between allele 1 and 2, the different effects on cytotoxicity are likely independent of the pore forming activity of PLY. One possibility is that the different alleles confer the toxin some membrane selectivity depending on the membrane composition (66). Alleles 2 and 10 both carry D380N, suggesting this residue could mediate efficient membrane engagement to epithelial cells by domain 4, which is missing from allele 1. Furthermore, our results are consistent with the findings of Serra et al. (2024) (67) which suggested an association between the D380N substitution and increased cytotoxicity. Our data provide additional evidence and reveal important nuances regarding this relationship through independent experimental validation. Interestingly, D380N is the most frequently observed mutation among the 57 alleles identified (33.3%, 19/57). Conversely, our results show reduced hemolytic activity of allele 10, which carries four additional substitutions/deletions in domain 3 (T154M, A265S, V270Δ, and K271Δ) as compared to alleles 1 and 2. The mutations/deletions in the TMH2 region (A265S, V270Δ, and K271Δ) carried by this allele may increase the thermodynamic stability of domain 3, making the pre-pore-to-pore transition more difficult and thereby slowing the insertion of the TMH1/TMH2 β-hairpins, a mechanism analogous to that demonstrated for the rigidification of domain 3 by T172I in allele 5 (50). In addition, the T154M mutation in allele 10, located on the same face of the β1 strand of domain 3 as tyrosine Y150, which is involved in the intermolecular cation–π interaction Y150–K288, could sterically disrupt β1–β4 pairing between neighboring monomers and thereby impair oligomerization or pre-pore geometry (50). Taken together, our data show that although hemolytic activity is a good mechanistic readout for pore formation on RBCs, it is a poor proxy for the overall biological activity of PLY which may indicate that the cytotoxicity in epithelial cells could be due to a PLY function independent of pore formation.

We show that epithelial cell cytotoxicity correlates with tissue invasiveness as alleles 2 and 10 drive invasion both in the nasal and lung tissues. It is important to note that although we show that bacterial burdens are identical in nasal lavages between all strains when looking at bacterial colonies, this measure only recovers bacteria in the nasal cavities and not present within the tissue. The measure for strains carrying alleles 2 and 10 could be an underestimate in the nasal lavage as histology staining suggests these are present within the tissues as well. Therefore, *in vitro* cell cytotoxicity as measured by LDH release is a good measure for the capacity to invade tissues *in vivo*.

More suprisingly than tissue invasion, our data point to a role of PLY in driving tissue tropism. The pulmonary burdens of strains carrying alleles 2 and 10 exceed that of allele 1 by 100-fold in bronchoalveolar lavage fluids (BALFs) and 1,000-fold in lung tissue. These results could be explained by a higher ability of strains carrying alleles 2 and 10 to descend into the lungs. A higher PLY-driven inflammatory shedding from nasopharyngeal secretions (68) for alleles 2 and 10 could lead to the generation of particles causing microaspiration toward the lungs and generate further bacterial burden, similarly to what has been shown for transmission (1, 37). If shedding and droplet spread rely on PLY-mediated epithelial cytotoxicity, the allelic variation we describe here may therefore also extend to transmission: strains carrying alleles 2 and 10, which are more cytotoxic, could be shed and tranmitted more efficiently than strains carrying allele1, as has previously been shown (68). Another explanation for the difference in bacterial burden in the lung could be a better clearing of the strain carrying allele 1 compared with those carrying allele 2 and 10. It is possible that alleles 2 and 10 could better subvert opsonophagocytosis than allele 1 thereby promoting proliferation and dissemination (41, 42, 69). Alternatively, the strain carrying allele 1 could be more sensitive to immune cell killing by neutrophil or monocytes, which are heavily recruited to the site of infection.

Strickingly, our data show that neutrophil and monocyte recruitment does not correlate with bacterial burden. As many immune cells are recruited by allele 1 bearing strain as with allele 2 eventhough the later has 1,000 times higher CFUs counts. Given that we recovered bacteria 48h post-challenge, we do not know if at an earlier time point allele 1 allowed infection in the lung, but was subsequently cleared at 48h, which would explain the high number of neutrophils and monocytes detected. If this were the case, allele 2 would allow bacteria to better survive neutrophil and monocyte killing, which is a hypothesis that could be tested in future studies. We further propose that neutrophils could be amplifying the tissue damage observed upon infection with the strain expressing allele 10. Indeed, we find that although alleles 2 and 10 display equal in *in vitro* cytotoxicity on epithelial cells; they produced distinct lesions characterize by alveolar architecture loss (allele 2) versus basement-membrane rupture (allele 10). The more extensive immunostaining for myeloperoxidase (MPO) enzymatic protein in lesions associated with allele 10 reflects substantial neutrophil infiltration. A larger infiltrate would entail proportionally greater elastase release following PLY-induced neutrophil lysis, thereby contributing to tissue damage (70, 71). In addition, we observe an increase in the amount of PLY protein detected for allele 10, which could further contribute to increased tissue damage.

Our results establish that the phenotypic effect of PLY allelic variation is background-dependent and allele-specific, consistent with epistasis for certain alleles. Allele 1 retained its attenuated phenotype across two genomic backgrounds, indicating an additive, background-independent effect. Importantly, inserting allele 1 in an otherwise virulent and invasive strain renders it non cytotoxic and with a reduced in vivo dissemination. The robustness of this allele across different backgrounds is further illustrated by the large number of GPSCs in which it is found. In contrast, allele 10, which normally is non cytotoxic in its original lineage, GPSC 15, shows high cytotoxicity in the GPSC 27 background, displays absence of cytotoxicity in its original lineage, GPSC 15, suggesting that its full phenotypic potential is only expressed in certain genetic contexts. This finding is further supported by the observation that allele 10 is exclusively found in only one GPSC. The importance of the backfround could be du to the influence of other bacterial factors on PLY activity. The capsule modulates the accessibility of surface structures to antibodies and complement (72, 73), and capsular type can influence PLY-mediated effects (74). Although our results show that in the isogenic GPSC 27 background capsule loss did not alter in vitro phenotypes, we cannot exclude an important role of the capsule *in vivo*. Additionally, context-dependent differences in endogenous H_2_O_2_ production could also affect PLY’s ability to modulate epithelial damage (75, 76). Thus, we hypothesize that epistasis modulates the phenotypic expression of certain PLY variants. By limiting the epithelial cytotoxicity of certain alleles (e.g., allele 10) in the respiratory tract, the combination with other bacterial factors may promote asymptomatic carriage, the primary reservoir for transmission (1, 68), while allowing these alleles to retain their invasive potential under different conditions. Therefore, we propose that maintaining allelic diversity at the *ply* locus may preserve cryptic variants that can be selected when recombination places them into new genetic backgrounds(77–80). Epistasis in these new combinations exposes variation that would otherwise remain hidden, making it immediately available to selection without waiting for *de novo* mutation (81, 82). In evolutionary terms allelic diversity thereby decouples adaptation from the supply rate of *de novo* mutation: recombination reassembles pre-existing variants into new genetic combinations, epistasis exposes their latent phenotypic effects, and selection can act on this variation immediately, as for instance upon vaccine-induced serotype shifts (83).

## MATERIALS AND METHODS

### Analysis of the invasiveness of different PLY alleles

To quantify invasive disease potential for for each ply allele with more than 10 genomes, we calculated pooled odds ratios relating the prevalence of disease isolates to carriage isolates using two year- and age-matched datasets from South Africa and United states (8) (https://doi.org/10.5281/zenodo.25128779). In brief, the invasive pneumococcal disease (IPD) and carriage isolates from the United States were collected through the Active Bacterial Core (ABC) surveillance system of the US Centers for Disease Control and Prevention and from children in Massachusetts (84), respectively. In South Africa, the IPD isolates were collected through nationwide, laboratory-based IPD surveilance programme of the National Institute for Communicable Disease (85), while carriage isolates originated from cohort studies conducted in Soweto and Agincourt (86) PLY amino acid sequences were extracted by *in silico* PCR (forward: 5′-ATGGCAAATAAAGCAGTAAA-3′; reverse: 5′-CTAATCATTTTCTACCTTAT-3′) from dataset (Supplementary Fig.S1B). When the *ply* gene was split across two contigs, partial sequences were manually extracted and assembled. Lineages were defined using genome-wide variation to assign Global Pneumococcal Sequence Clusters (GPSCs) by PopPUNK v2.7.7 with PopPUNK GPS Database (https://zenodo.org/records/22817145).

### Bacterial strains and growth conditions

All *Streptococcus pneumoniae* strains and mutant derivatives were cultured on 5% Columbia blood agar plates or in Brain Heart Infusion (BHI) broth (Difco, 241830) at 37°C with 5% CO_2_ to mid-exponential phase (OD_600_ ∼0.6). Bacterial stocks were prepared in BHI broth supplemented with 15% glycerol and stored at −80°C for up to 3 months.

### Generation of mutants

Strains used in this study are listed in Table 1. Strains CI195, CI196, and CI198 were generated in P2423, a serotype 4 background carrying a point mutation in *rpsL*, a tool used for genetic constructs (gift from Pr Jeffrey N. Weiser, New York University Langone Health, US; Supplementary Fig. S2). Genomic DNA was extracted using the DNeasy® Blood & Tissue Kit (Qiagen, 69504) with Gram-positive pretreatment, and the 1,000-bp regions up- and downstream of the *ply* gene from P2406 (serotype 4), CI31 (serotype 6B), and CI30 (serotype 7F) were amplified by PCR using primers PlyF_1kb and PlyR_1kb (Table 2) with Phusion High-Fidelity DNA Polymerase (Thermo Fisher, F-530S). PCR fragments were transformed into P2423 to replace the Janus cassette (*kan*, *rpsL+*) at the *ply* locus in the presence of competence-stimulating peptide 2 (CSP-2, 100 ng/mL; MCE, HY-P2522). Transformants were selected for loss of kanamycin resistance (500 µg/mL) and acquisition of streptomycin resistance (200 µg/mL), as encoded by the Janus cassette, and confirmed by sequencing the *ply* region using Ply_F, Ply_R, Ply_5U, and PlyintRev primers (Table 2).

**Table 1.** Bacterial strains.

| Strain n° | Description | Source or reference |
|---|---|---|
| P2423 | P2406, ΔPly::Janus cassette, Km<sup>r</sup> Sm<sup>s</sup> | Zafar et al, 2016(55) |
| P2406 | TIGR4 strain, rpsl1 K56N Sm<sup>R</sup> | Zafar et al, 2016(55) |
| CI31 | 6B strain, MLST90, CNRP43494, GPSC 23 | from CNRP |
| CI30 | 7F strain, MLST191, CNRP43824, GPSC 15 | from CNRP |
| CI50 | TIGR4 strain | from Germany* |
| P2422 | P2406Δcps::Sweet Janus cassette, Km<sup>r</sup> Sm<sup>s</sup> Su<sup>s</sup> | Zafar et al, 2016(55) |
| CI195 | P2423, Ply allele1 from CI31, Km<sup>s</sup> Sm<sup>r</sup> | This study |
| CI196 | P2423, Ply allele2 from P2406, Km<sup>s</sup> Sm<sup>r</sup> | This study |
| CI197 | P2423, Ply allele10 from CI30, Km<sup>s</sup> Sm<sup>r</sup> | This study |
| CI199 | CI195Δcps::Sweet Janus cassette from P2422, Km<sup>r</sup> Sm<sup>s</sup> Su<sup>s</sup> | This study |
| CI200 | CI196Δcps::Sweet Janus cassette from P2422, Km<sup>r</sup> Sm<sup>s</sup> Su<sup>s</sup> | This study |
| CI201 | CI197Δcps::Sweet Janus cassette from P2422, Km<sup>r</sup> Sm<sup>s</sup> Su<sup>s</sup> | This study |
| CI29 | Serotype 1, MLST306, CNRP43494 | from CNRP |

Sm, streptomycin; Km, kanamycin; Su, sucrose ; CNRP, Centre National Référence du Pneumocoque, CHI-Créteil, France ; \* Thomas Köhler and Sven Hammerschmidt, University of Greifswald

**Table 2.**
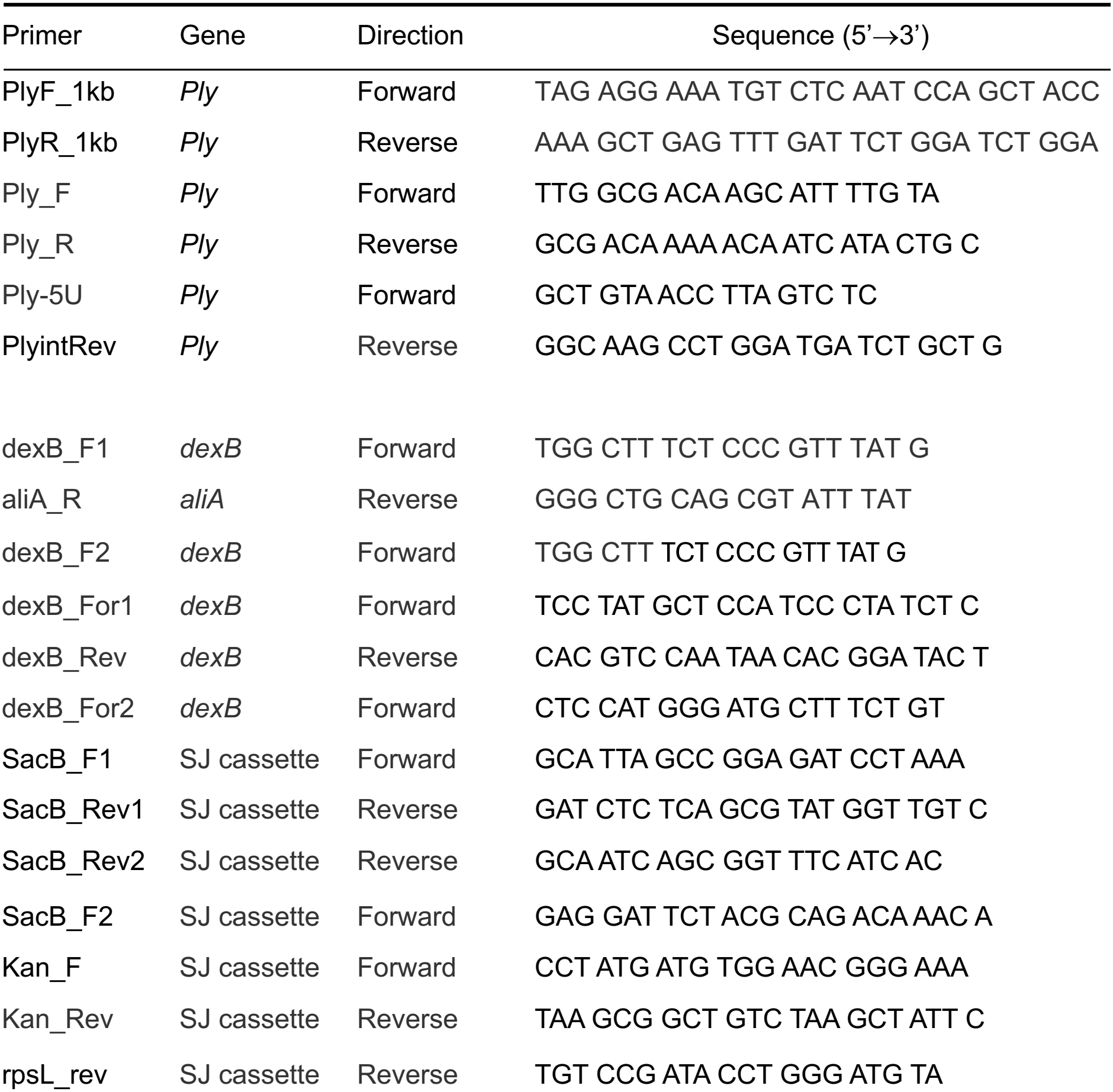
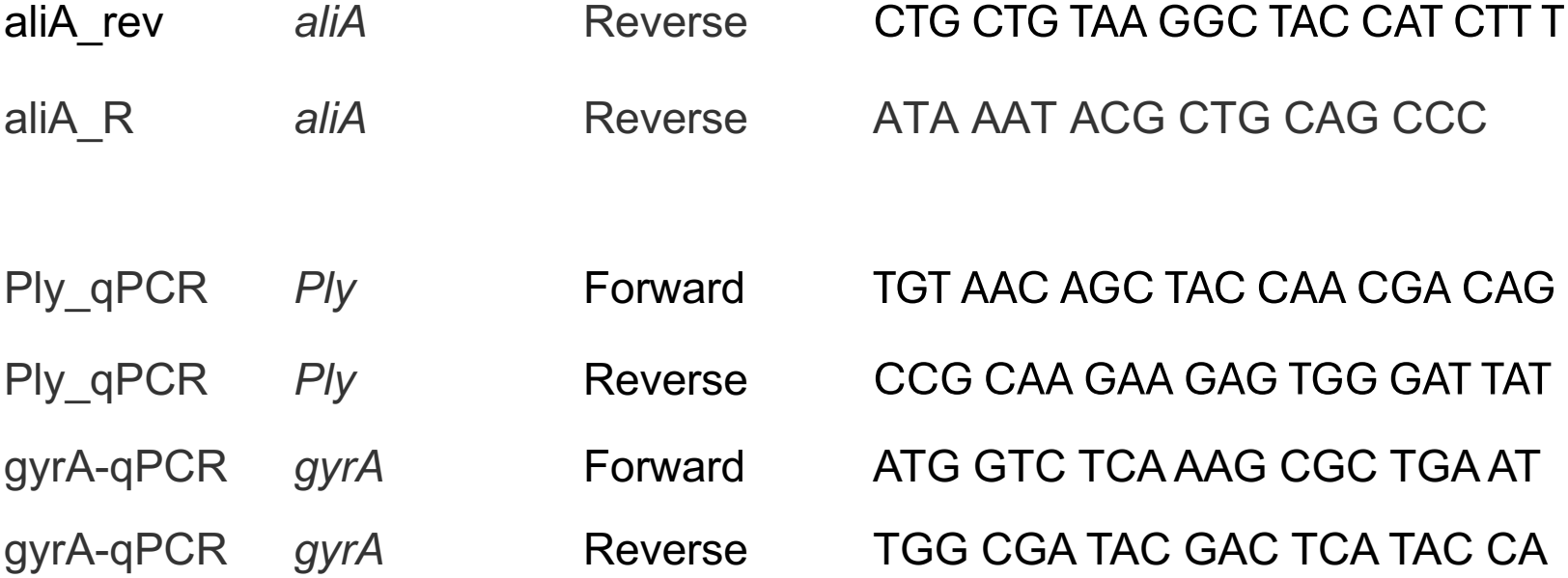
Primers for mutant construction and qRT-PCR.

To construct the acapsular mutants CI199, CI200, and CI201, the “Sweet Janus” cassette (*sacB-kan-rpsL+*), which replaces the entire capsule region in P2422 (a P2406 derivative), was amplified with the flanking 1,000-bp regions upstream (*dexB*) and downstream (*aliA*) using primers dexB_F and aliA_R (Tables 1 and 2). PCR fragments were transformed into CI195, CI196, and CI197 to replace the capsule biosynthesis locus (*cps*) via homologous recombination in the presence of CSP-2 (100 ng/mL). Transformants were selected on blood agar plates containing kanamycin (500 µg/mL) and on plates containing streptomycin (200 µg/mL) plus sucrose (10% w/v), reflecting gain of kanamycin resistance and streptomycin sensitivity upon Sweet Janus insertion. Constructs were confirmed by sequencing the *cps* region with primers listed in Table 2 (Supplementary Fig. S3).

### Protein extraction from bacteria

Pneumococci were grown in 10 mL of Brain Heart Infusion (BHI) broth at 37°C under 5% CO_2_ to mid-exponential phase (OD_600_ ∼0.6). For extracellular fractions, 8 mL of culture were centrifuged (4,000 × g, 18 min, 4°C), and supernatants were filter-sterilized (0.2 µm Minisart syringe filter, Sartorius, SLGVR33RS) and concentrated 10-fold using Amicon Ultra-15 10k centrifugal filters (Millipore, UFC901024; 4,000 × g, 40 min, 4°C) to retain proteins >20-25 kDa. For cell fractions, 2 mL of culture were centrifuged (10,000 × g, 3 min, 4°C), and pellets were washed with PBS and resuspended in 70 µL of cell wall digestion buffer (30% sucrose, 10 mM Tris-HCl pH 7.0, cOmplete™ Protease Inhibitor Cocktail [Roche, 04693116001], 1 mg/mL lysozyme, 35 U mutanolysin [Sigma-Aldrich, M9901]) and gently shaken for 3 h at 37°C. Protoplasts were sedimented by centrifugation (14,100 × g, 10 min, 4°C), and the supernatant containing cell wall proteins was collected. Protoplasts were then lysed in 50 mM Tris-HCl pH 7.5 and centrifuged again to obtain the cytoplasmic protein (CP) fraction. Stationary-phase cultures (10 mL) were processed identically. Total protein concentrations in all fractions were determined by Bradford assay (Bio-Rad, 5000205) using bovine serum albumin as the standard (Bio-Rad, 5000206).

### Quantification of Ply production

Protein fractions (10 µg; supernatant, CW, and protoplast) were mixed with 4X Laemmli buffer (Bio-Rad, 1610747), heat-denatured at 100°C for 5 min, separated on 4–15% SDS-PAGE, and transferred to PVDF membranes using a Trans-Blot Turbo System (Bio-Rad, 1704150) at 2.5 A/25 V for 7 min. Membranes were blocked for 1 h in TBS-Tween 20 (0.1%) with 5% milk, then incubated for 1 h at room temperature (RT) with primary antibodies: anti-PLY (1:500; Santa Cruz Biotechnology, sc-80500), anti-EF-Tu (1:5,000; gift from Pr Olivier Dussurget, Institut Pasteur, Paris, France) as a protoplast control, or anti-PavB (1:5,000; gift from Pr Sven Hammerschmidt, University of Greifswald, Germany) as a CW fraction control. After washing (TBS-0.1%Tween20), membranes were incubated for 1 h at RT with HRP-conjugated secondary antibodies (1:10,000; anti-mouse IgG-HRP, Millipore BI2413C for PLY and PavB; anti-rabbit IgG-HRP, Millipore BI2407 for EF-Tu). Immunoreactive bands (53 kDa PLY, 43 kDa EF-Tu, 91 kDa PavB) were visualized using Clarity™ Western ECL Substrate (Bio-Rad, 1705060) and imaged on a ChemiDoc™ Imaging System (Bio-Rad) with Image Lab 6.1 software (Bio-Rad).

PLY-probed membranes were then stripped for 1 h at RT (0.2 M glycine, 1% Tween 20, 0.1% SDS, pH 2.2). After washing (PBS then, TBS-0.1%Tween20), membranes were blocked for 1 h at RT in TBS-Tween 20 (0.1%) with 5% BSA, and re-probed for 1 h at RT with anti-Enolase primary antibody (1:250,000; gift from Dr Christophe Grangeasse, UMR5086, Université Claude Bernard Lyon, France). Membranes were washed (TBS-0.1%Tween20) and incubated with anti-rabbit IgG-HRP secondary antibody (1:10,000; Millipore BI2407) for 1 h at RT. The 48 kDa Enolase immunoreactive bands were visualized as described above.

### Extraction of total RNA from bacteria and RT-qPCR analysis

Bacterial cultures were mixed with RNAprotect™ Bacteria Reagent (Qiagen, 76506) for RNA stabilization and stored at −80°C. Samples were thawed, centrifuged (5,000 × g, 10 min, 4°C), and pellets were resuspended in lysis buffer (30 mM Tris-HCl pH 8, 1 mM EDTA pH 8, 15 mg/mL lysozyme [Roche, 10837059001], 20 U/µL SUPERase-In™ RNase inhibitor [Invitrogen, AM2694], 1 mg/mL proteinase K [Invitrogen, EO0491]) and incubated at room temperature for 15 min with mixing (10 sec every 2 min). Total RNA was extracted using the RNeasy® Mini Kit (Qiagen, 74104) following the manufacturer’s instructions, quantified by spectrophotometry (DeNovix DS-11FX+), and 1,000 ng was reverse-transcribed using the iScript™ gDNA Clear cDNA Synthesis Kit (Bio-Rad, 1725035). qRT-PCR was performed with 10 ng cDNA using iTaq™ Universal SYBR® Green Supermix (Bio-Rad, 1725124) on a CFX384™ Real-Time System (Bio-Rad, 1855484), with cycling conditions of 95°C for 3 min, followed by 40 cycles of 95°C for 5 sec and 60°C for 30 sec, and a melting curve analysis (65– 95°C, 0.5°C increments). Primers are listed in Table 2. Gene expression was normalized to the constitutive housekeeping gene *gyrA* and quantified using the comparative cycle threshold (2^-ΔCT) method.

### Hemolysis assay

Nunc V-bottom 96-well plates (Thermo Fisher, 277143) were coated with 2% BSA in PBS for 1 h at 37°C. Protein fractions (10 µg; culture supernatant, CW, and protoplast) were serially diluted two-fold in 0.1% BSA-PBS within coated plates. Washed horse red blood cells (1.5 × 10⁸ cells/mL) were added at equal volume, and plates were incubated for 30 min at 37°C, then centrifuged (250 × g, 10 min). Hemolysis was visually assessed, with the endpoint defined as 50% lysis, estimated by comparing the erythrocyte pellet size to the PBS control well (0% lysis). Absorbance of supernatants was measured at 540 nm to quantify hemolysis, expressed in hemolytic units (HU) calculated from the EC_50_ (the concentration yielding half-maximal lysis), with maximal lysis (100%) defined as RBCs lysed in H_2_O.

### Epithelial cells and culturing conditions

The A549 lung cells line (ATCC CCL-185), a type II pneumocyte-like model was cultured in F-12K medium (Gibco, 21127-030) supplemented with 10% fetal calf serum (FCS) and 1% (2 mM) L-glutamine, and passaged using 0.05% trypsin-EDTA (Gibco, 25300-054). The RPMI 2650 nasal septum-derived epithelial cells line (ATCC CCL-30), a nasal epithelium model was cultured in Advanced MEM (Gibco, 12492-013) supplemented with 2.5% FCS and 2% (4 mM) L-glutamine, and passaged using accutase solution (Sigma, A6964). All cell lines were incubated at 37°C in a humidified atmosphere with 5% CO_2_.

For infection assays, A549 cells (0.8 × 10⁵ cells/mL) or RPMI 2650 cells (2 × 10⁵ cells/mL) were seeded in 24-well plates (TPP, 92024) two days before infection. A549 cells were serum-starved (0.25% FCS) with 1% (2 mM) L-glutamine for 24 h prior to infection.

### Bacterial infection

Mid-exponential phase bacteria were diluted to a multiplicity of infection (MOI) of 10 in serum-starved medium (0.25% FCS) with 1% (2 mM) L-glutamine for A549 cells or in Advanced MEM (Gibco, 12492013) supplemented with 2.5% FCS and 4 mM L-glutamine for RPMI 2650 cells. After infection, cells were washed twice with PBS to remove unattached bacteria and cultured in medium containing penicillin-streptomycin (10 µg/mL) and gentamicin (200 µg/mL for A549 cells; 25 µg/mL for RPMI 2650 cells). To quantify cell-associated bacteria at 1 h post-infection, PBS-washed cells were lysed with sterile H_2_O, and lysates were serially diluted and plated on 5% Columbia blood agar plates, followed by overnight incubation at 37°C with 5% CO_2_. Colonies were counted to determine colony-forming units (CFUs).

### Lactate dehydrogenase (LDH) cytotoxicity assay

After 1 h and 24h of *S. pneumoniae* infection, the supernatants were recovered and filtered to perform cell LDH release measurements. The assay was performed using the Cytotox 96 kit (Promega G1780) according to the manufacturer’s recommendations. Absorbance readings were obtained at 490 nm using Cytation 5 reader (BioTek Agilent, Gen5 3.11.19 software). Results in percentage were calculated using the formula: % cytotoxicity = 100 X (Experimental LDH Release (OD_490_)/Maximum LDH Release (OD_490_)).

### Ethics statement

Animals were housed in the Institut Pasteur animal facilities accredited by the French Ministry of Agriculture for performing experiments on live rodents. Work on animals was performed in compliance with French and European regulations on care and protection of laboratory animals (EC Directive 2010/63, French Law 2013-118, February 6th, 2013). All experiments were approved by the Ethics Committee #89 and registered under the reference # 170005

### Mouse housing conditions

Animals are maintained on the Institut Pasteur campus in BIME animal facility (registered by French Ministry of Agriculture under licence B-75-15-01-1). The facility has central air conditioning equipment which maintains a constant temperature of 22 ± 2 °C (air is first cooled then warmed, and hygrometry is ∼55% ±10%). Air is renewed at least 20 times per hour in animal rooms. Fluorescent light is provided with a 14:10 h light: dark cycle. Animals are kept either in individually ventilated cages (IVCs) or in isolators depending on the pathogen class. All cages comply with European regulations in terms of floor surface per animal. Care of animals: The bedding used for mice is spruce cracks. Food is purchased from manufacturer and provided as irradiated (10 kGy) pellets (10mm in dia.). Water is deionized and autoclaved in bottles. Cages are cleaned in large cage washers. They are filled with spruce cracks (+ three dental rolls), stacked on dedicated transport rolls and autoclaved in double-door autoclaves. Animals are changed weekly. Mice are handled with forceps.

### Mouse intranasal challenge and sample collection

Female C57BL/6JRj mice (6-7 weeks old; Janvier Labs) were anesthetized by intraperitoneal injection of a xylazine (10 mg/kg)/ketamine (100 mg/kg) mixture in 0.9% NaCl, then inoculated intranasally with ∼5 × 10⁶, ∼5 × 10⁷, or ∼3 × 10⁸ CFU of the different *Streptococcus pneumoniae* strains. Animals were monitored daily, and disease progression was scored as follows: 0 (healthy), 1 (slightly ruffled coat, transient ocular discharge), 2 (marked piloerection, intermittent hunched posture, persistent oculo-nasal discharge, intermittent abnormal breathing), or 3 (humane endpoint reached). Mice were euthanized by CO_2_ asphyxiation on days 2 or 3 post-inoculation. The upper respiratory tract (nose and upper trachea) was lavaged via a 20-gauge intravenous catheter inserted into the trachea with 1 mL of sterile PBS, collected at the nose to obtain nasal lavage fluid. The lower respiratory tract (lower trachea and bronchi) was lavaged similarly, with fluid collected by aspiration to obtain broncho-alveolar lavage fluid (BALF). Lungs and spleen were harvested and stored in 1 mL of sterile PBS.

### Preparation of samples for Flow cytometry acquisition and CFUs counting

Lungs and spleens were weighed, cut into small pieces, and incubated for 30 min at 37°C in enzyme mix (100 µg/mL DNase I [Sigma, DN251G], 1 mg/mL collagenase D [Roche, 11088882001], 3% FCS, 2.4 mg/mL dispase [Gibco, 17105-041] in PBS). Digested tissues were mechanically dissociated through a 100-µm cell strainer (Corning, 352360) and washed with MB buffer (0.4% EDTA, 0.5% FCS in PBS). After centrifugation (1,400 rpm, 7 min, 4°C), pellets were resuspended in 1X RBC lysis buffer (BioLegend, 420301) for 3 min at 4°C, washed with MB buffer, and resuspended in FC block solution (BD Pharmingen™, 553142, 1:50 in MB buffer). Nasal lavages and BALFs were processed identically, with pellets resuspended in 1X RBC lysis buffer, washed, and resuspended in FC block solution.

Aliquots of each sample (lung, spleen, lavages) were centrifuged (1,400 rpm, 7 min, 4°C) in 96-well round-bottom plates (TPP, 92097) and stained with an antibody mix (1:100 in FACS buffer) containing CD3e-BUV737 (BD Biosciences, 612771), CD45-BUV395 (BD Biosciences, 564279), NK1.1-BV785 (BioLegend, 108749), CD11b-BV605 (BioLegend, 101237), Ly6G-BV421 (BD Biosciences, 562737), MHCII-FITC (BioLegend, 155504), CD64-PE-Cy7 (Sony, 238567), SiglecF-PE (BD Biosciences, 552126), and Ly6C-APC-Cy7 (eBioscience, 17-5932-82). After 30 min at 4°C in the dark, Fixable Viability Dye eFluor 780 (Affymetrix eBioscience/Thermo Fisher, 13539140; 1:1,000 in PBS) was added for 5 min at 4°C. Samples were washed with PBS, centrifuged, fixed with eBioscience Fixation/Permeabilization Diluent (Invitrogen, 00-5223-56) for 3 min at 4°C, quenched with PBS, centrifuged, and resuspended in PBS. Cells were filtered through a 70-µm filter (Corning, 431751) and analyzed on a CytoFLEX XL flow cytometer (Beckman Coulter) using FlowJo software. Bacterial loads in digested lungs, spleens, BALFs, and nasal lavages were determined by serial dilution plating on 5% Columbia blood agar plates supplemented with 5 µg/mL gentamicin.

### Histology and immunofluorescence

Nasal cavities and lungs were fixed in 4% paraformaldehyde (Electron Microscopy Sciences, 15710) for 24 h, washed in PBS, cryoprotected in 20% sucrose at 4°C for 24 h, embedded in Tissue-Tek® O.C.T. Compound (Sakura Finetek, 4583), and frozen in pre-cooled isopentane (−140°C). Cryosections (8 µm; Leica CM3050) were collected on Superfrost™ Plus slides (Thermo Fisher, 10149870) and air-dried overnight at room temperature (RT).

For MPO immunostaining, antigen retrieval was performed in Tris-EDTA buffer pH 9.0 (Abcam, ab93684) for 15 min at 120°C (2100 Retriever). Sections were permeabilized and blocked for 1 h at RT in 0.5% BSA, 0.5% Tween-20, and 10% normal donkey serum (Abcam, ab7475), then incubated with goat anti-MPO antibody (R&D Systems, AF3667; 1:100) for 2 h at RT. After washes in 0.1% Tween-20, sections were incubated with Alexa Fluor™ 488-conjugated anti-goat antibody (Invitrogen, A11055; 1:500) for 1 h at RT, counterstained with DAPI (1 µg/mL; Merck, MBD0015), mounted in Fluoromount-G™ (Interchim, FP483331), and imaged on a Zeiss Imager M2 confocal microscope (ZEN software, Carl Zeiss).

*Spn* immunostaining was performed on an automated BOND-RX™ platform (Leica Biosystems). Antigen retrieval was performed in ER2 buffer pH 9.0 (Leica, AR9640) for 20 min at 95°C. Sections were blocked with Smart Block (Candor Bioscience, 113-500) for 30 min, incubated with an in-house anti-pneumococcal antibody (1:500) for 1 h at RT, washed (Leica, AR9590), and incubated with Alexa Fluor™ 633-conjugated secondary antibody (Invitrogen, A21071; 1:600) for 45 min at RT. After DAPI counterstaining, slides were mounted in Fluoromount-G™ and whole-slide imaged on a Zeiss Axioscan 7 slide scanner (Hamamatsu Orca Flash 4.0 sCMOS camera, ZEN 3.9 software) in the far-red channel (200 ms exposure, unidirectional scanning).

For hematoxylin and eosin (H&E) staining, sections were processed on an automated Leica ST5020 stainer: rehydrated in PBS (10 min), stained with haemalum (1 min), differentiated in saturated lithium carbonate (10 sec), counterstained with eosin (10 min), dehydrated in graded ethanol and xylene (2 × 2 min each), and coverslipped (Leica CV5030) with Leica mounting medium. Whole-slide digitization was performed on a Zeiss Axioscan 7 (brightfield, 40× objective, automatic mosaic stitching).

### Statistical analysis

Statistical tests are reported in the figure legends. Appropriate parametric or nonparametric tests were used. Data plots and statistics were generated using Prism (version 10, GraphPad Software Inc.).

## ACKNOWLEDGMENTS

We would like to thank Jeffrey N. Weiser, NY University Langone Health, US; Thomas Köhler and Sven Hammerschmidt, University of Greifswald, Germany and Emmanuelle Veron, Centre National de reference des Pneumocoques, CHI, Creteil, France for their generous gift of *S. pneumoniae* strain of mutants and wild strain of *S.pneumoniae*. We would like to thank Melanie Juchet-Martin and David Hardy of the Histopathology Core Facility of C2RA, Institut Pasteur for selecting the morphological approaches and processing the histopathological sections, as well as for their help with histological analysis and critical reading of histology part. We thank the staff of the Central Animal Facility of C2RA for the care of animals used in experimentation to produce mice for the *in vivo* experiment. We would like to thank Christophe Grangeasse, UMR5086 Université Claude Bernard Lyon, France; Sven Hammerschmidt, University of Greifswald, Germany and Olivier Dussurget, Institut Pasteur, Paris, France, for providing us with different antibodies for immunoblot. We were thankful to Jeffrey N. Weiser and Justin A. Thornton for critical reading of this manuscript. We were thankful to all members of Chromatin and Infection Unit for their precious advice throughout the project.

## AUTHOR CONTRIBUTIONS

C.Chevalier coordinated the study; C.Chevalier and M.A.Hamon conceived and designed all experiments; C.Chevalier performed experiments and analyzed data; L.Le Chevalier-Sontag contributed to the *in vivo* experiments and the histopathological analysis; C.Garcia Rodriguez and E. Gomez Perdiguero performed acquisition of cells and the analysis of the immune response; H.C.H.Hung and S.W.Lo performed analysis of the invasiveness of different PLY alleles; L.Gonzalez-Smith contributed to the Hemolytic activity; E. Csaba Pal contributed to the generation of mutants. C.Chevalier and M.A.Hamon conceived and wrote the manuscript. M.A.Hamon supervised the work and secured the funding. All authors approved the final manuscript.

## CONFLICT OF INTEREST

The authors declare no competing interests. The funders had no role in the design of the study; in the analyses, or interpretation of data; in the writing of the manuscript; or in the decision to publish the results.

**Figure S1: (A)** Summary of sampling strategies for invasive pneumococcal disease and carriage isolates in the United States and South Africa. **(B)** The age- and country-matched collection of 2,283 pneumococcal isolates from children under seven years of age in South Africa and United States. **(C)** Amino acid substitutions in pneumolysin across 57 alleles, with allele 1 as reference.

**Figure S2: Generation of mutant strains with different Ply alleles.** The 2 steps were described in detail in Materials and Methods section. **(A)** Step 1 represents the constructions of 3 strains CI195, CI196 and CI197 (see Table 1). Arrows represent primers used to amplify fragments of the different Ply alleles by PCR (see Table 2). The red crosses represent transformation by homologous recombination with CSP-2. The red arrow represents mutant strains obtained after antibiotic selection (Sm^r^: Streptomycin resistant and Km^s^: Kanamycin sensitive). **(B)** Step 2 represent the constructions of 3 strains CI199, CI200 and CI201 capsule-deficient mutants (see Table 1). Arrows represent primers used to amplify fragments of the “Sweet Janus” cassette by PCR (see Table 2). The red crosses represent transformation by homologous recombination with CSP-2. The red arrow represents mutant strains obtained after antibiotic selection (Km^r^: Kanamycin resistant, Sm^s^ Su^s^: Streptomycin and Sucrose sensitive).

**Figure S3:** Sequences alignments (ApE software) upstream of the PLY region and of the Ply allele-1, −2, and −10 from CI195, CI196, and CI197 strains following step 1 of the constructions. (A) DNA sequence with the ATG initiation codon (in blue box and arrow) and nucleotide mutated or deleted △ (-) highlighted in red (in red boxes) for CI195, CI196 and CI197 strains. (B) Protein sequence of PLY allele −1, −2 and −10 from CI195, CI196 and CI197 strains. Amino acid mutated and deleted (-) highlighted in red bold (in red boxes), codon stop (star).

**Figure S4:** Representative image of immunoblot detection of PLY and αEnolase. **(A)** At mid-exponential and stationary phase to quantify the PLY level according to alleles in the supernatant and in each fraction. **(B)** Immunoblot to control each fraction: PavB (control CW fraction) and α-EF-Tu (control protoplast fraction).

**Figure S5: Hemolytic assay.** In culture supernatant, cell wall and protoplast fractions of PLY allele −1 (blue), −2 (orange) and −10 (green) mutant strains ± capsule (Cps) in BHI during bacterial growth at mid-exponential phase ∼0.6 OD_600_ **(A)** and stationary phase **(B)**, in cell culture medium at mid-exponential phase ∼0.6 OD_600_ **(C)**. Pore-forming activity of different PLY alleles in the red blood cell (RBC) membrane is estimated by the amount of haemoglobin released into the supernatant and measured by absorbance at 540 nm. Haemolytic units were calculated from the EC_50_ (the concentration that gives half-maximal lysis), the control maximal lysis (100% lysis) is same quantity of RBC lysed in H_2_O. Photos display dilution of protein fractions between 2 and 2048 and UD (undiluted) with 15.10^8^ horse red blood cells (RBC)/mL. No hemolytic control (NH) is serotype 1 strain with allele 5 (CI29 strain). Controls PBS (0% lysis) and RBC lysed in H_2_O (100% lysis). Bars represent mean ± SEM of n = 3 or 4 biological replicates. Statistical significance was determined by Ordinary one-way ANOVA multiple comparisons (ns: no significant, **p < 0.007, ***p < 0.0005, ****p < 0.0001).

**Figure S6: Epithelial cytotoxicity of different PLY alleles following 1 h challenge and 23 h of antibiotics treatment.** Cell membrane integrity was measured by lactate dehydrogenase (LDH) release assay in RPMI 2650 nasal septum-derived epithelial cells **(A)** and A549 type II-like lung epithelial cells **(B)** at 24-hour post challenge clearance bacterial with PLY allele −1 (blue), −2 (orange) and −10 (green) mutant strains ± capsule (Cps) at MOI 10 and uninfected cells (white). LDH release is expressed as a percentage cytotoxicity of total cell lysis induced by chemical detergent. Bars represent mean ± SEM of n = 2-3 (6-9 tech rep) biological replicates. Statistical significance was determined by Ordinary one-way ANOVA multiple comparisons (ns: no significant).

**Figure S7: Mouse intranasal challenge, sample collection and Flow cytometry acquisition.** Gating strategy used to identify myeloid-cell subsets in Mock-infected **(A)** and infected **(B)** lungs. After the exclusion of debris and doublets, immune cells were identified by CD45^+^ staining. Neutrophils, alveolar macrophages and eosinophils are defined with the following specific markers respectively: SiglecF^-^ Ly6-G^+^, SiglecF^+^ CD11b+ CD64^high^ and SiglecF^+^ CD11b^+^ CD64^low^ and monocytes are defined with the following specific markers respectively: SiglecF^-^ Ly6-G^-^ CD11b^-^, SiglecF^-^ Ly6-G^-^ CD11b+ and SiglecF^-^ Ly6-G^-^ CD11b^+^ MHCII^low^.

**Figure S8: Innate Immune response with different PLY alleles.** In Nasal lavage (NAL) **(A)**, BALF **(B),** spleen **(C)** of mice. Mice were challenged intranasally with ∼4.10^8^ CFU of PLY allele 1 (CI195 strain), PLY allele 2 (CI196 strain), PLY allele 10 (CI197 strain) and PBS (mock), then collection of nasal lavages, BALFs and spleens at 2 days post-challenge. Neutrophils (CD45+ CD3e- CD11b+ Ly6G+), MHCII high (including macrophages and dendritic cells) (CD45+ Ly6G- SiglecF- CD11b^high^ CD3e- MHCII^high^), Eosino (CD45+ CD3e- CD11b+ SiglecF+), Resident alveolar macrophages in BALFs, recruited macrophages in NAL and Red pulp Macrophages (RPMs residents) in spleen (CD45+ Ly6G- CD11b-). n = 2 biological replicates, mean ± SEM. Statistical significance was determined by ordinary one-way ANOVA (ns: no significant, *p < 0.05, **p < 0.01, ***p < 0.001, ****p < 0.0001).

## REFERENCES

1. Weiser JN, Ferreira DM, Paton JC. 2018. Streptococcus pneumoniae: Transmission, colonization and invasion. Nat Rev Microbiol. Nature Publishing Group 10.1038/s41579-018-0001-8.

2. Jacques LC, Green AE, Barton TE, Baltazar M, Aleksandrowicz J, Xu R, Trochu E, Kadioglu A, Neill DR. 2023. Influence of Streptococcus pneumoniae Within-Strain Population Diversity on Virulence and Pathogenesis. Microbiol Spectr 11.

3. Kadioglu A, Weiser JN, Paton JC, Andrew PW. 2008. The role of Streptococcus pneumoniae virulence factors in host respiratory colonization and disease. Nat Rev Microbiol 10.1038/nrmicro1871.

4. Marquart ME. 2021. Pathogenicity and virulence of Streptococcus pneumoniae: Cutting to the chase on proteases. Virulence. Bellwether Publishing, Ltd. 10.1080/21505594.2021.1889812.

5. Mitchell AM, Mitchell TJ. 2010. Streptococcus pneumoniae: Virulence factors and variation. Clinical Microbiology and Infection. Blackwell Publishing Ltd 10.1111/j.1469-0691.2010.03183.x.

6. Rowe HM, Karlsson E, Echlin H, Chang TC, Wang L, van Opijnen T, Pounds SB, Schultz-Cherry S, Rosch JW. 2019. Bacterial Factors Required for Transmission of Streptococcus pneumoniae in Mammalian Hosts. Cell Host Microbe 25:884–891.e6.

7. Bentley SD, Aanensen DM, Mavroidi A, Saunders D, Rabbinowitsch E, Collins M, Donohoe K, Harris D, Murphy L, Quail MA, Samuel G, Skovsted IC, Kaltoft MS, Barrell B, Reeves PR, Parkhill J, Spratt BG. 2006. Genetic analysis of the capsular biosynthetic locus from all 90 pneumococcal serotypes. PLoS Genet 2:0262–0269.

8. Gladstone RA, Lo SW, Lees JA, Croucher NJ, van Tonder AJ, Corander J, Page AJ, Marttinen P, Bentley LJ, Ochoa TJ, Ho PL, du Plessis M, Cornick JE, Kwambana-Adams B, Benisty R, Nzenze SA, Madhi SA, Hawkins PA, Everett DB, Antonio M, Dagan R, Klugman KP, von Gottberg A, McGee L, Breiman RF, Bentley SD. 2019. International genomic definition of pneumococcal lineages, to contextualise disease, antibiotic resistance and vaccine impact. EBioMedicine 43:338–346.

9. Paton JC, Trappetti C. 2019. Streptococcus pneumoniae Capsular Polysaccharide. Microbiol Spectr 7.

10. Chaguza C, York A, Lo SW, Kalizang’oma A, Gladstone RA, Kwambana-Adams BA, Cave R, Klugman KP, Andam CP, Heyderman RS, McGee L, Rosch JW, Croucher NJ, Bentley SD, Weinberger DM. 2026. The global evolutionary dynamics of natural capsule switching in a human-restricted bacterial pathogen 10.64898/2026.09.24.752487.

11. Wyres KL, Lambertsen LM, Croucher NJ, McGee L, Von Gottberg A, Liñares J, Jacobs MR, Kristinsson KG, Beall BW, Klugman KP, Parkhill J, Hakenbeck R, Bentley SD, Brueggemann AB. 2013. Pneumococcal capsular switching: A historical perspective. Journal of Infectious Diseases 207:439–449.

12. Bentley SD, Lo SW. 2021. Global genomic pathogen surveillance to inform vaccine strategies: a decade-long expedition in pneumococcal genomics. Genome Med. BioMed Central Ltd 10.1186/s13073-021-00901-2.

13. Georgieva M, Kagedan L, Lu YJ, Thompson CM, Lipsitch M. 2018. Antigenic variation in Streptococcus pneumoniae PspC promotes immune escape in the presence of variant-specific immunity. mBio 9.

14. Hollingshead SK, Becker R, Briles DE. 2000. Diversity of PspA: Mosaic Genes and Evidence for Past Recombination in Streptococcus pneumoniaeINFECTION AND IMMUNITY.

15. Yun KW, Lee H, Choi EH, Lee HJ. 2015. Diversity of pneumolysin and pneumococcal histidine triad protein D of Streptococcus pneumoniae isolated from invasive diseases in Korean children. PLoS One 10.

16. Paton JC. 1995. Plasmid 24, 156-161 50 NakayamaAppl. Environ. Microbiol. American Society for Microbiology.

17. Rossjohn J, Feil SC. 1997. Structure of a Cholesterol-Binding, Thiol-Activated Cytolysin and a Model of Its Membrane FormCell.

18. Balachandran P, Hollingshead SK, Paton JC, Briles DE. 2001. The autolytic enzyme lytA of Streptococcus pneumoniae is not responsible for releasing pneumolysin. J Bacteriol 183:3108–3116.

19. Greene NG, Narciso AR, Filipe SR, Camilli A. 2015. Peptidoglycan Branched Stem Peptides Contribute to Streptococcus pneumoniae Virulence by Inhibiting Pneumolysin Release. PLoS Pathog 11.

20. Price KE, Greene NG, Camilli A. 2012. Export requirements of pneumolysin in Streptococcus pneumoniae. J Bacteriol 194:3651–3660.

21. Price KE, Camilli A. 2009. Pneumolysin localizes to the cell wall of streptococcuspneumoniae. J Bacteriol 191:2163–2168.

22. Lawrence SL, Feil SC, Morton CJ, Farrand AJ, Mulhern TD, Gorman MA, Wade KR, Tweten RK, Parker MW. 2015. Crystal structure of Streptococcus pneumoniae pneumolysin provides key insights into early steps of pore formation. Sci Rep 5.

23. Tilley SJ, Orlova E V., Gilbert RJC, Andrew PW, Saibil HR. 2005. Structural basis of pore formation by the bacterial toxin pneumolysin. Cell 121:247–256.

24. Van Pee K, Mulvihill E, Müller DJ, Yildiz Ö. 2016. Unraveling the Pore-Forming Steps of Pneumolysin from Streptococcus pneumoniae. Nano Lett 16:7915–7924.

25. Vögele M, Bhaskara RM, Mulvihill E, van Pee K, Yildiz Ö, Kühlbrandt W, Müller DJ, Hummer G. 2019. Membrane perforation by the pore-forming toxin pneumolysin. Proc Natl Acad Sci U S A 116:13352–13357.

26. Hirst RA, Kadioglu A, O’Callaghan C, Andrew PW. 2004. The role of pneumolysin in pneumococcal pneumonia and meningitis. Clin Exp Immunol 10.1111/j.1365-2249.2004.02611.x.

27. Aguilar JL, Kulkarni R, Randis TM, Soman S, Kikuchi A, Yin Y, Ratner AJ. 2013. Phosphatase-Dependent Regulation of Epithelial Mitogen-Activated Protein Kinase Responses to Toxin-Induced Membrane Pores. PLoS One 4.

28. Fickl H, Cockeran R, Steel HC, Feldman C, Cowan G, Mitchell TJ, Anderson R. 2005. Pneumolysin-mediated activation of NFκB in human neutrophils is antagonized by docosahexaenoic acid. Clin Exp Immunol 140:274–281.

29. Domon H, Hirayama S, Isono T, Maekawa T, Terao Y. 2026. Extracellular pneumolysin enhances the activation of cytosolic pattern-recognition receptor NOD2 through its pore-forming activity. Microbiol Spectr 14.

30. Wolfmeier H, Schoenauer R, Atanassoff AP, Neill DR, Kadioglu A, Draeger A, Babiychuk EB. 2014. Ca2+-dependent repair of pneumolysin pores: A new paradigm for host cellular defense against bacterial pore-forming toxins. Biochim Biophys Acta Mol Cell Res 1853:2045–2054.

31. Larpin Y, Besançon H, Iacovache MI, Babiychuk VS, Babiychuk EB, Zuber B, Draeger A, Köffel R. 2020. Bacterial pore-forming toxin pneumolysin: Cell membrane structure and microvesicle shedding capacity determines differential survival of immune cell types. FASEB Journal 34:1665–1678.

32. Pereira JM, Xu S, Leong JM, Sousa S. 2022. The Yin and Yang of Pneumolysin During Pneumococcal Infection. Front Immunol. Frontiers Media S.A. 10.3389/fimmu.2022.878244.

33. Malley R. 2003. Recognition of pneumolysin by Toll-like receptor 4 confers resistance to pneumococcal infection. PNAS 100:1966–1971.

34. Cao J, Chen T, Gong Y, Ying B, Li D, Xu W, Zhang X, Wang L, Yin Y. 2010. Molecular mechanisms of the secretion of cytokines and chemokines from human monocytes activated by pneumococcal surface protein A (PspA): Roles of mitogen-activated protein kinases and NF-kappaB. Microb Pathog 48:220–229.

35. Idowu T, Lokken-Toyli K, Yeung S, Weiser JN. 2026. Immune pathways that regulate neutrophil activation and replenishment prevent persistent pneumococcal colonization. PLoS Pathog 22.

36. Jones MR, Simms BT, Lupa MM, Kogan MS. 2005. Lung NF-κB Activation and Neutrophil Recruitment Require IL-1 and TNF Receptor Signaling during Pneumococcal Pneumonia 1.

37. Narciso AR, Dookie R, Nannapaneni P, Normark S, Henriques-Normark B. 2025. Streptococcus pneumoniae epidemiology, pathogenesis and control. Nat Rev Microbiol. Nature Research 10.1038/s41579-024-01116-z.

38. Schmeck B, Zahlten J, Moog K, Van Laak V, Huber S, Hocke AC, Opitz B, Hoffmann E, Kracht M, Zerrahn J, Hammerschmidt S, Rosseau S, Suttorp N, Hippenstiel S. 2004. Streptococcus pneumoniae-induced p38 MAPK-dependent phosphorylation of RelA at the interleukin-8 promotor. Journal of Biological Chemistry 279:53241–53247.

39. Zhang R, Fang K, Mu C, Zhang L. 2024. Cold-inducible RNA-binding protein induces inflammatory responses via NF-κB signaling pathway in normal human bronchial epithelial cells infected with streptococcus pneumoniae. Int Immunopharmacol 127.

40. Gil E, Noursadeghi M, Brown JS. 2022. Streptococcus pneumoniae interactions with the complement system. Front Cell Infect Microbiol. Frontiers Media S.A. 10.3389/fcimb.2022.929483.

41. Mitchell TJ, Andrew PW, Saunders FK, Smith AN, Boulnois GJ. 1991. Complement activation and antibody binding by pneumolysin via a region of the toxin homologous to a human acute-phase protein. Mol Microbiol 5:1883–1888.

42. Paton’ JC, Rowan-Kelly B, Ferrante2 A. 1984. NOTES Activation of Human Complement by the Pneumococcal Toxin PneumolysinINFECTION AND IMMUNITY.

43. Rubins JB, Charboneau D, Paton JC, Mitchell TJ, Andrew PW, Janoff EN. 1995. Dual function of pneumolysin in the early pathogenesis of murine pneumococcal pneumonia. Journal of Clinical Investigation 95:142–150.

44. Yuste J, Botto M, Paton JC, Holden DW, Brown JS. 2005. Additive Inhibition of Complement Deposition by Pneumolysin and PspA Facilitates Streptococcus pneumoniae Septicemia.

45. Lucas R, Sridhar S, Rick FG, Gorshkov B, Umapathy NS, Yang G, Oseghale A, Verin AD, Chakraborty T, Matthay MA, Zemskov EA, White R, Block NL, Schally A V. 2012. Agonist of growth hormone-releasing hormone reduces pneumolysin-induced pulmonary permeability edema. Proc Natl Acad Sci U S A 109:2084–2089.

46. Lucas R, Yang G, Gorshkov BA, Zemskov EA, Sridhar S, Umapathy NS, Jezierska-Drutel A, Alieva IB, Leustik M, Hossain H, Fischer B, Catravas JD, Verin AD, Pittet JF, Caldwell RB, Mitchell TJ, Cederbaum SD, Fulton DJ, Matthay MA, Caldwell RW, Romero MJ, Chakraborty T. 2012. Protein kinase C-α and arginase I mediate pneumolysin-induced pulmonary endothelial hyperpermeability. Am J Respir Cell Mol Biol 47:445–453.

47. Nishimoto AT, Rosch JW, Tuomanen EI. 2020. Pneumolysin: Pathogenesis and Therapeutic Target. Front Microbiol. Frontiers Media S.A. 10.3389/fmicb.2020.01543.

48. Marshall JE, Faraj BHA, Gingras AR, Lonnen R, Sheikh MA, El-Mezgueldi M, Moody PCE, Andrew PW, Wallis R. 2015. The crystal structure of pneumolysin at 2.0Å resolution reveals the molecular packing of the pre-pore complex. Sci Rep 5.

49. van Pee K, Neuhaus A, D’Imprima E, Mills DJ, Kühlbrandt W, Yildiz Ö. 2017. CryoEM structures of membrane pore and prepore complex reveal cytolytic mechanism of Pneumolysin. Elife 6.

50. Badgujar DC, Anil A, Green AE, Surve MV, Madhavan S, Beckett A, Prior IA, Godsora BK, Patil SB, More PK, Sarkar SG, Mitchell A, Banerjee R, Phale PS, Mitchell TJ, Neill DR, Bhaumik P, Banerjee A. 2020. Structural insights into loss of function of a pore forming toxin and its role in pneumococcal adaptation to an intracellular lifestyle. PLoS Pathog 16.

51. Jefferies JMC, Johnston CHG, Kirkham LAS, Cowan GJM, Ross KS, Smith A, Clarke SC, Brueggemann AB, George RC, Pichon B, Pluschke G, Pflüger V, Mitchell TJ. 2007. Presence of nonhemolytic pneumolysin in serotypes of Streptococcus pneumoniae associated with disease outbreaks. Journal of Infectious Diseases 196:936–944.

52. Küng E, Coward WR, Neill DR, Malak HA, Mühlemann K, Kadioglu A, Hilty M, Hathaway LJ. 2014. The pneumococcal polysaccharide capsule and pneumolysin differentially affect CXCl8 and IL-6 release from cells of the upper and lower respiratory tract. PLoS One 9.

53. Bryant JC, Dabbs RC, Oswalt KL, Brown LR, Rosch JW, Seo KS, Donaldson JR, McDaniel LS, Thornton JA. 2016. Pyruvate oxidase of Streptococcus pneumoniae contributes to pneumolysin release. BMC Microbiol 16:1–12.

54. Bazant J, Ott B, Hudel M, Hain T, Lucas R, Mraheil MA. 2023. Impact of Endogenous Pneumococcal Hydrogen Peroxide on the Activity and Release of Pneumolysin. Toxins (Basel) 15.

55. Ammar Zafar M, Kono M, Wang Y, Zangari T, Weisera JN. 2016. Infant mouse model for the study of shedding and transmission during streptococcus pneumoniae monoinfection. Infect Immun 84:2714–2722.

56. Li Y, Thompson CM, Lipsitch M. 2014. A modified Janus cassette (sweet Janus) to improve allelic replacement efficiency by high-stringency negative selection in Streptococcus pneumoniae. PLoS One 9.

57. Warrier I, Ram-Mohan N, Zhu Z, Hazery A, Echlin H, Rosch J, Meyer MM, van Opijnen T. 2018. The Transcriptional landscape of Streptococcus pneumoniae TIGR4 reveals a complex operon architecture and abundant riboregulation critical for growth and virulence. PLoS Pathog 14.

58. Connor MG, Camarasa TMN, Patey E, Rasid O, Barrio L, Weight CM, Miller DP, Heyderman RS, Lamont RJ, Enninga J, Hamon MA. 2021. The histone demethylase KDM6B fine-tunes the host response to Streptococcus pneumoniae. Nat Microbiol 6:257–269.

59. Edward P. Garvey and C. Robert Matthews. 1989. Effects of Multiple Replacements at a Single Position on the Folding and Stability of Dihydrofolate Reductase from Escherichia coli. Biochemistry 28:2083–2093.

60. Tadokoro T, Kazama H, Koga Y, Takano K, Kanaya S. 2013. Investigating the structural dependence of protein stabilization by amino acid substitution. Biochemistry 52:2839–2847.

61. Nakamura Y, Gojobori T, Ikemura T. 2000. Codon usage tabulated from international DNA sequence databases: status for the year 2000Nucleic Acids Research.

62. Gamble CE, Brule CE, Dean KM, Fields S, Grayhack EJ. 2016. Adjacent Codons Act in Concert to Modulate Translation Efficiency in Yeast. Cell 166:679–690.

63. Buhr F, Jha S, Thommen M, Mittelstaet J, Kutz F, Schwalbe H, Rodnina M V., Komar AA. 2016. Synonymous Codons Direct Cotranslational Folding toward Different Protein Conformations. Mol Cell 61:341–351.

64. Liu Y. 2020. A code within the genetic code: Codon usage regulates co-translational protein folding. Cell Communication and Signaling. BioMed Central Ltd 10.1186/s12964-020-00642-6.

65. Paton JC. 1995. Plasmid 24, 156-161 50 NakayamaAppl. Environ. Microbiol. American Society for Microbiology.

66. Ganpule S, Vijaya AK, Sukova A, Preta G. 2022. Membrane Cholesterol Content and Lipid Organization Influence Melittin and Pneumolysin Pore-Forming Activity. Toxins (Basel) 14.

67. Serra S, Iannotti V, Ferrante M, Tofiño-Vian M, Baxendale J, Silberberg G, Kohler TP, Hammerschmidt S, Ulijasz AT, Iovino F. 2024. The single D380 amino acid substitution increases pneumolysin cytotoxicity toward neuronal cells. iScience 27.

68. Zafar MA, Wang Y, Hamaguchi S, Weiser JN. 2017. Host-to-Host Transmission of Streptococcus pneumoniae Is Driven by Its Inflammatory Toxin, Pneumolysin. Cell Host Microbe 21:73–83.

69. Rubins JB. 1996. Distind Roles for Pneumolysin’s Cytotoxic and Complement Activities in the Pathogenesis of Pneumococcal Pneumonia. Am J Respir Crit Care Med 153:1339–1346.

70. Domon H, Oda M, Maekawa T, Nagai K, Takeda W, Terao Y. 2016. Streptococcus pneumoniae disrupts pulmonary immune defence via elastase release following pneumolysin-dependent neutrophil lysis. Sci Rep 6.

71. Zysk G, Bejo L, Schneider-Wald BK, Nau R, Heinz H-P. 2000. Induction of necrosis and apoptosis of neutrophil granulocytes by Streptococcus pneumoniaeBlackwell Science.

72. Hammerschmidt S, Wolff S, Hocke A, Rosseau S, Müller E, Rohde M. 2005. Illustration of pneumococcal polysaccharide capsule during adherence and invasion of epithelial cells. Infect Immun 73:4653–4667.

73. Zangari T, Zafar MA, Lees JA, Abruzzo AR, Bee GCW, Weiser JN. 2021. Pneumococcal capsule blocks protection by immunization with conserved surface proteins. NPJ Vaccines 6.

74. Kadioglu A, Taylor S, Iannelli F, Pozzi G, Mitchell TJ, Andrew PW. 2002. Upper and lower respiratory tract infection by Streptococcus pneumoniae is affected by pneumolysin deficiency and differences in capsule type. Infect Immun 70:2886– 2890.

75. Duane PG, Rubins JB, Weisel HR, Janoff2’ EN. 1993. Identification of Hydrogen Peroxide as a Streptococcus pneumoniae Toxin for Rat Alveolar Epithelial CellsINFECTION AND IMMUNITY.

76. Pericone CD, Overweg K, Hermans PWM, Weiser JN. 2000. Inhibitory and Bactericidal Effects of Hydrogen Peroxide Production by Streptococcus pneumoniae on Other Inhabitants of the Upper Respiratory TractINFECTION AND IMMUNITY.

77. Henriques-Normark B, Blomberg C, Dagerhamn J, Bättig P, Normark S. 2008. The rise and fall of bacterial clones: Streptococcus pneumoniae. Nat Rev Microbiol 10.1038/nrmicro2011.

78. Nicholas J. Croucher. 2011. Rapid Pneumococcal Evolution in Response to Clinical Interventions. Science (1979) 331:430–434.

79. Chewapreecha C, Harris SR, Croucher NJ, Turner C, Marttinen P, Cheng L, Pessia A, Aanensen DM, Mather AE, Page AJ, Salter SJ, Harris D, Nosten F, Goldblatt D, Corander J, Parkhill J, Turner P, Bentley SD. 2014. Dense genomic sampling identifies highways of pneumococcal recombination. Nat Genet 46:305–309.

80. Mostowy R, Croucher NJ, Hanage WP, Harris SR, Bentley S, Fraser C. 2014. Heterogeneity in the Frequency and Characteristics of Homologous Recombination in Pneumococcal Evolution. PLoS Genet 10.

81. Paaby AB, Rockman M V. 2014. Cryptic genetic variation: Evolution’s hidden substrate. Nat Rev Genet. Nature Publishing Group 10.1038/nrg3688.

82. Zheng J. 2019. Cryptic genetic variation accelerates evolution by opening access to diverse adaptive peaks. Science (1979) 365:347–252.

83. Weinberger DM, Malley R, Lipsitch M. 2011. Serotype replacement in disease after pneumococcal vaccination. The Lancet. Elsevier B.V. 10.1016/S0140-6736(10)62225-8.

84. Croucher NJ, Finkelstein JA, Pelton SI, Mitchell PK, Lee GM, Parkhill J, Bentley SD, Hanage WP, Lipsitch M. 2013. Population genomics of post-vaccine changes in pneumococcal epidemiology. Nat Genet 45:656–663.

85. Gentile Á. 2015. Effects of vaccination on invasive pneumococcal disease in South Africa. Arch Argent Pediatr. Sociedad Argentina de Pediatria 10.1056/nejmoa1401914.

86. Javaid N, Olwagen C, Nzenze S, Hawkins P, Gladstone R, McGee L, Breiman RF, Bentley SD, Madhi SA, Lo S. 2022. Population genomics of pneumococcal carriage in South Africa following the introduction of the 13-valent pneumococcal conjugate vaccine (PCV13) immunization. Microb Genom 8.

